# Astrocytes respond to neuronally shed SorCS1 to sculpt synapses and shape cognitive modalities

**DOI:** 10.64898/2026.12.25.776791

**Authors:** Lilian Kisiswa, Dongik Park, Dragos Niculescu, Ea Trond Hvid Jensen, Peter Lund Ovesen, Karen Marie Juul Sørensen, Pia Boxy, Fabia Febbraro, Andreea Cornelia Udrea, Mads Kjølby, Peter Breining, Anne Kerstine Glintborg Jensen, Asami Tanimura, Sierra Lyn Wittrup Olsen, Stella Solveig Nolte, Nelson Ferreira, Thomas Boesen, Hans Christian Beck, Vladmir Matchkov, Guido Hermey, Joris de Wit, Martin R. Larsen, Mark Denham, Thomas E. Willnow, Anders Nykjær

**Affiliations:** The Danish National Research Foundation Center, PROMEMO, Aarhus University, Aarhus, Denmark; Danish Research Institute of Translational Neuroscience (DANDRITE)–Nordic EMBL Partnership for Molecular Medicine, Aarhus University, Aarhus, Denmark; Department of Biomedicine, Aarhus University, Denmark; Department of Molecular Biology and Genetics, Aarhus University, Denmark; Department of Biochemistry and Molecular Biology, University of Southern Denmark, Denmark; Max-Delbrueck Center for Molecular Medicine, Berlin, Germany; Institute of Clinical Research, University of Southern Denmark; Center for Clinical Proteomics, Department of Clinical Biochemistry, Odense, University Hospital, Denmark; Institute for Molecular Neurogenetics, Center for Molecular Neurobiology Hamburg, University Medical Center Hamburg-Eppendorf, Hamburg 20251, Germany; VIB-KU Leuven Center for Brain & Disease Research, Leuven, Belgium

## Abstract

Astrocyte-neuron communication is essential for synaptic plasticity and behaviour. Several astrocytic factors contribute to synaptic growth and function, but how neurons instruct astrocytes to produce specific ensembles of signals is unknown. Here, we show that neurons release the ectodomain of the receptor SorCS1 in an activity-dependent manner. In primary cultures, soluble SorCS1 binds the BDNF receptor TrkB:T1 on astrocytes, activating the STAT3 pathway. The astrocytes in turn release synapse-modulating factors that enhances synapse size, presynaptic vesicle numbers and expression of ionotropic glutamate receptors. In mice, this strengthens the synaptic input to hippocampal granule cells and rescues recognition, but not fear, memory in SorCS1-deficient animals. Our findings identify soluble SorCS1 as a neuronal signal to astrocytes that strengthens synaptic function and specify cognitive performance.

## Introduction

Astrocytes influence many behaviours including learning, memory, fear, decision-making, and addiction (*1–4*). They achieve this task through a tight bidirectional communication with neurons. A well-studied astrocyte-neuronal communication channel is at the tripartite synapses. Most synapses in the mature central nervous system (CNS) are enwrapped by astrocytic processes, forming an integral functional compartment of the tripartite synapse(*5–9*). It is estimated that a single astrocyte can ensheathe as many as 100 000 synapses(*7*) ensuring astrocytes involvement in synaptic function(*6*). At the synapses, they modulate synaptic function by regulating ionic balance, basal synaptic transmission, neuromodulation and transmitters homeostasis, after responding to synaptic activity(*4, 5, 10–14*). The astrocytes respond to neuronal activity by increasing intracellular calcium (Ca^2+^), leading to the release of neuroactive molecules, including adenosine triphosphate (ATP), glutamate, adenosine, D-serin, lactate, tumor necrosis factor-alpha (TNF-α), neurotrophins and other synaptotrophic proteins, that ultimately can influence synapse structure and activity (*15–22*). For example, astrocytic glutamate facilitates presynaptic N-methyl-D-aspartate (NMDA) receptor expression, whereas TNF-α promotes synaptic insertion of α-amino-3-hydroxy-5-methyl-4-isoxazopropionic acid (AMPA) receptors modulating homeostatic scaling (*23, 24*). The expression and secretion of synaptotrophic factors by astrocytes are thought to be regulated by several molecules including neurotransmitters and ATP (*6, 14*), however, these signals are insufficient to trigger the specific astrocytic responses required for the controlled release of distinct synaptotrophic factors. It is therefore paramount to identify activity-dependent neuronal factors that promotes selectivity of astrocyte, enabling them to secrete distinct suites of synaptotrophic factors, that can control synapse structure, their functions and specific behaviours.

We identify the shedded ectodomain of the sorting receptor CNS expressed 1 (soluble SorCS1) a member of the vacuolar protein sorting protein (VPS10P) domain receptor gene family(*25, 26*) as a signalling molecule that neurons use to request a specific function from astrocytes. SorCS1 comprises of 28 exons of which the first 24 encode the extracellular domains and exons 25 to 28 encode the transmembrane and the four distinct tails variants, each with different consensus motifs for sorting and signalling(*25, 26*). SorCS1 is a key regulator of synaptic function, and it is enriched in the somato-dendritic compartment and postsynaptic densities (PSD) (*27, 28*). In dendrites, it mediates sorting of membrane proteins required for polarization, stability, and functionality of the synapses including, neurexins (Nrxn), neuroligins (Nlgn), and AMPA receptor subunits(*27*). We previously showed that in cultured Chinese hamster ovary cells (CHO-K1), SorCS1 undergoes ectodomain shedding at high rate facilitated primarily by the sheddase, tumour necrosis factor alpha-converting enzyme (TACE)(*29*). However, it remains unknown whether SorCS1 shedding occurs *in vivo* and, if so, whether it acts to downregulate expression of the full-length receptor, scavenge ligands as a decoy, or act as a signalling molecule.

Here, we demonstrate that the SorCS1 protein is expressed exclusively by neurons and is shed into the extracellular space in an activity-dependent manner. We identify the soluble SorCS1 domain (sol-SorCS1) as a protein that neurons use as a “currency” to request modulation of glutamatergic synapses from cortical and hippocampal astrocytes. Upon binding to the TrkB.T1 receptor on astrocytes, sol-SorCS1 activates the STAT3 pathway by a mechanism that works through phosphorylation of tyrosine (Tyr) 705 residues of STAT3. The sol-SorCS1-activated astrocytes in turn, secrete an ensemble of synaptotrophic proteins to increase the size of the synapses by raising the levels of glutamate receptors (GluR2) and NMDA receptor 2A and B (GluN2A and GluN2B) in the postsynaptic synapse compartment. This process leads to increased network activity and specifies cognitive functions in mice.

## Materials and methods

### Animals

All animal experiments were conducted in accordance with the Danish Animals Experimental Inspectorate Under the Ministry of Justice. Mice were housed in a 12-hour light/dark cycle and fed a standard chow diet and water *ad libitum*. The C57/BL6J (wild type) mice were used in the experiments. The previously generated mutant mouse line used were *Sorcs1^Δ25-28^* (Ovesen et al., Manuscript submitted), *Sorcs1^HA^* mice(*27*) kept in C57/BL6J background and *SorCS1^-/-^*(*62*), kept in C57/BL6N background.

### Chemical LTP

Brains from P14 *Sorcs1^HA^* pups were sectioned into 400 μm coronal sections in ice-cold oxygenated artificial cerebrospinal fluid (ACSF; 126 mM NaCl (Sigma-Aldrich, S9888), 2.5 mM KCl (Sigma-Aldrich, 529552), 1.25 mM NaH_2_PO_4_ (Sigma-Aldrich, S9763), 2.5 mM CaCl_2_, 1.3 mM MgCl_2_, 26 mM NaHCO_3_ (Sigma-Aldrich, S5761) 10 mM D-glucose (Merck, G8270)). From each mouse 4-6 acute slices containing the middle part of the cortex with hippocampus were collected and incubated in oxygenated ACSF at room temperature for 24-hours. Chemical LTP (cLTP) was induced following a previously published protocol(*63*). Slices were stimulated with 50 μM forskolin (Tocris, 1099), 100 nM rolipram (Sigma-Aldrich, R6520) and 100 μM picrotoxin (Tocris, 1123) in oxygenated Mg^2+^free ACSF for 16 min. Slices were subsequently washed with PBS and incubated in oxygenated ACSF with Mg^2+^ for 1 or 3 hours. After incubation, slices and ACSF were collected, and protein extracted. As controls, slices subjected to no treatment (control) or only stimulated with DMSO in Mg^2+^ free ACSF were included. Proteins were precipitated from ACSF by use of acetone. Pre chilled (-20 °C) 100% (v/v) acetone was added to the ACSF in a ratio of 6:1 and incubated overnight at -20 °C. Protein from the slices was extracted as described above.

### Human CSF collection

The human CSF samples used for the experiments were remaining samples from patients suspected to have meningitis. Once all the tests were done and patients deemed meningitis-free, instead of discarding the remaining samples, the CSF was given to us. We did not receive any information regarding the patients except that the CSF was derived from adult patients. The collection and donation of CSF to science was done according to Aarhus University Hospital regulation.

### Generation of human cortical organoids

Generation of cerebral organoids was done following published protocols(*64, 65*). Briefly, iPSCs were resuspended in StemFlex medium (Stem Cell, 08570) containing 10 mM Rock inhibitor Y-27623 (Cayman, 10005583) and 2000 cells per well were seeded in a 96-well ultra-low attachment plate. Cells were centrifuged at 100 g for 3 minutes and incubated at 37°C and 5% CO2 for 24 hours. After 24 hours, a half of the StemFlex media was removed from each well and embryoid body (EB) formation medium was added to the cells and incubated for 5 days with a half of EB formation medium changed on day 2. On day 5, EB were moved to a new 96-well plate containing induction medium and incubator for 5 days. On day 10 the EB were embedded in Matrigel (BD Biosciences, 356234). The embedded EB were plated in an ultra-low attachment 6-well plate containing maturation medium. After 24 hours incubation in maturation media and detachment of EB, the plate was incubated on an orbital shaker set to 74 rpm. The organoids were cultured for another 11 days. Penicillin-streptomycin (ThermoFisher, 15140122) was added to the medium. The medium was changed every 2 days for duration of the cultures.

### Mouse primary astrocytes

#### Astrocyte enrichment

Astrocytes were isolated from neonatal mouse cortices. Briefly, wild type P0-P2 mouse cortices of both sexes were harvested and digested in Tryple Express medium (ThermoFisher, 12604-021) at 37°C for 30 minutes. Enzymatic reaction was stopped by adding equal volume of astrocytes culture media (DMEM; Merck, 61965-026), 10% fetal bovine serum (FBS, ThermoFisher, A5670701) and 1% penicillin/streptomycin). Single-cell suspensions were pelleted and resuspended in astrocytes culture media. Cells were plated at a density of 10-15 x 10^6^ in a T75 culture flask at 37°C and 5% CO_2_ for 7-8 days. Medium was changed every 2 days after platting. After 7-8 days, when astrocytes were confluent, the overlaying microglia and oligodendrocyte precursor cells (OPC) were removed by forceful, manual shaking of the closed flasks for 15 seconds until adherent monolayer of astrocytes remained. Astrocytes were detached from the flask using Tryple Express medium into a single-cell suspension ready for experiment.

#### A*strocyte culture experiments*

After splitting the cells, astrocytes were plated on 100 µg/ml poly-L-lysine (Merck, P6282) coated 22-mm diameter coverslips in astrocytes culture media overnight. The cells were treated with DMSO (control), PBS (control), neuronal conditional medium, neuronal conditional medium containing 300 nM TAPI or 1 μg/ml recombinant mouse SorCS1 (sol-SorCS1; R&D systems, 4395-SR) for 24 hours. Cells were fixed using 4% paraformaldehyde (PFA; ThermoFisher, 10426730) and 4% sucrose.

### Mouse neuronal and astrocyte mixed cultures

Cortical cells from P0 *Sorcs1^+/+^, Sorcs1^-/-^ or Sorcs1^Δ25^*^-28^ were seeded onto 22-mm glass coverslips coated with 100 µg/ml poly-L-lysine. The cells were cultured in neuronal growth medium (NGM) consisting of neurobasal (ThermoFisher, 21103049) medium supplemented with 1% B27 (ThermoFisher, 17504044), 1% glutamax (ThermoFisher, 11574466) and 100 U/ml penicillin/streptomycin.

### Mouse neuronal cultures

To obtain cultures containing only neurons, glial cells were removed from cortical mixed cultures by adding 5 nM AraC (Merck, C6645) to NGM during seeding and for the duration of the cultures.

### Human primary astrocyte cultures and stimulation

Passage four primary human astrocytes isolated from fetal cerebral cortex (ScienCell, 1800) were seeded at a density of 4 x 10^3^ onto 12 mm diameter coverslips in 24-well plate at 37°C with 5% CO2 in commercial astrocytes media (ScienCell, 1801) supplemented with 2% fetal bovine serum (ThermoFisher, A5670701), 1% astrocytes growth supplement and 1% penicillin/streptomycin. After 24 hours the cells were treated with PBS (control) or 1 μg/ml recombinant human SorCS1 (sol-SorCS1; R&D systems, 3457-SR)) for 24 hours. Cells were fixed using 4% PFA and 4% sucrose. For immunoprecipitation, the cells were not treated and harvested after reaching confluency.

### RT-PCR

RT-PCR was done on *Sorcs1^+/+^*and *Sorcs1^D25-28^* mice using OneTaq One-step kit (New Egland Biolabs, E5313S) according to protocol by manufacturer. The primers used for the detection of the different exons are as follows: SorCS1 forward AAG TCT CTG CTG GGA ACG CCA TAC TGC AAG; SorCS1 exon 24 reverse GTG GAC AAG AAC TTG GAC GCC AGG CTT CAG; SorCS1 exon 25 reverse GTA GGA AGG CAG AAG AAG AAA CAC ACA CC; SorCS1 exon 26 reverse GGG AGG GTA AAG CTA CTC TCC TTT TAA ACT TGT AG; SorCS1 exon 27 reverse CAG GGT GAG GGA CAC TGG GCC TGC TTT CAG; SorCS1 exon 28 reverse CGG ATC TCT TGG AAC TGA AGT TAC AGA TGC TTG. The RT-PCR products were run on a 2% agarose gel stained with GelRed (Millipore, SCT123).

### Human soluble SorCS1 ELISA

To detect SorCS1 in human cerebral spinal fluid (CSF) and in organoid medium, we developed an ELISA for human soluble SorCS1. Each well in a 96-well plate was overnight coated with 1 μg anti-human SorCS1 recognizing the EC-Domain, in 55 mM NaHCO_3_ (pH 9.8). The wells were subsequently blocked with 5% bovine serum albumin (BSA; Sigma-Aldrich A7888) in PBS (pH7.4) for an hour and then washed with PBS-tween. Samples, internal control, and standard were added to the wells and incubated overnight at 4 °C.

Standard curve was made using human SorCS1 antibody. 0.1 μg of detection antibody, diluted in phosphor saline buffer contain 1% tween (PBS-T) with 1% BSA was added to the wells and incubated at 37 °C for an hour. After washing, samples were incubated with the secondary antibody (anti-Goat-HRP, 1:1000), diluted in PBS-T with 1% BSA for one hour at room temperature. o-phenylenediamine dihydrochloride (OPD, Agilent Dako, S2045) was used to develop the plate and the reaction was stopped using 2 M sulphuric acid. Absorbance was read at 490 nm.

### Isolation of membrane protein

Isolation of astrocytic membrane proteins was performed using Mem-PER Plus Membrane Protein kit (ThermoFisher, 89842) following manufacturer’s instructions. Briefly, cultured astrocytes were washed with PBS and scraped from the plate. The cell pellet was washed in wash solution, centrifuged and supernatant discarded. The cell pellet was then resuspended in permeabilization buffer, homogenized, and incubated for 10 minutes on ice. After centrifugation, the supernatant containing cytosolic protein was discarded and the pellet was resuspended in solubilization buffer and incubated for 40 minutes at 4°C with constant mixing. After incubation the sample was centrifuged and the supernatant containing membrane proteins was used for further analysis.

### Immunoprecipitation

Total proteins from cell lysate, obtained using IP lysis buffer (ThermoFisher, 87787) or medium were incubated with anti-human SorCS1 overnight at 4°C and incubated with sepharose Protein-G beads (GE Healthcare, 17-0618-01). For cytosolic or membrane-bound proteins, samples were incubated with anti-TrkB antibody overnight at 4°C and incubated with sepharose Protein-G beads. Samples were them prepared for immunoblotting as described below.

### Protein collection

Total proteins were extracted from cultured primary astrocytes, cortical or hippocampal tissue using standard RIPA (ThermoFisher, 89900) lysis buffer containing protease (Roche, 11836170001) and phosphatase (Roche, 4906845001) inhibitors. Samples were incubated in the lysis buffer for 1 hour on ice, centrifuged at 10000 g for 15 minutes and supernatant collected. Protein concentrations were determined in BCA assay (ThermoFisher, 23225) or using NanoDrop.

### Isolation of synaptic protein

Synaptic proteins were extracted from cortical or hippocampal tissue using Syn-PER synaptic protein extraction kit (ThermoFisher, 87793) according to the manufacturer’s instructions. In brief, homogenized tissue was centrifuged at 1200xg for 10 minutes and the input fraction (supernatant) was collected. Additional centrifugation of supernatant at 15000 g for 20 minutes, yield non-synaptic fraction (supernatant) and synaptic fraction(pellet).

### Immunoblotting

Protein samples containing equal amounts of proteins were prepared in SDS-PAGE and boiled for 95°C for 10 minutes before electrophoresis on 4-12% gels. Proteins were transferred to PVDF membranes. Membranes were blocked with 5% non-fat milk and incubated with primary antibodies overnight at 4°C. Membranes were then washed 3 times for 10 minutes each time in PBST followed by incubation with appropriate HRP-conjugated secondary antibodies for 1 hour at room temperature. After three washes, the membranes were developed using the ECL Advanced Western blotting detection kit (ThermoFisher, 34577) and imaged using a chemiluminescent western blot imaging system, iBlot. Image analysis and quantification of band intensities were done using ImageJ software. Membranes were stripped and re-blotted for loading control. The antibodies used in this study are listed in Table 1.

**Table 1:** List of antibodies used in this study.

| **Antibodies** | **Supplier** | **IDENTIFIER** | **RRID** |
|---|---|---|---|
| Mouse monoclonal anti-ASCA-2 | Miltenyi Biotec | 130-123-284 | AB_2811488 |
| Mouse monoclonal anti-β III tubulin | R&D Systems | MAB1195 | AB_ 357520 |
| Rabbit polyclonal anti-Flag | Cell Signalling | #2368 | AB_ 2217020 |
| Rat monoclonal anti-CD16/CD32 | BD Biosciences | 553142 | AB_ 357520 |
| Rat monoclonal anti-CD45 | Biolegend | 103111 | AB_ 312976 |
| Rabbit monoclonal anti-cFOS | Cell signalling | 2250 | AB_ 2247211 |
| Mouse monoclonal anti-Gephyrin | Synaptic Systems | 147111 | AB_394657 |
| Rabbit polyclonal anti-glial fibrillary acidic protein (GFAP) | Agilent Dako | Z0334 | AB_10013382 |
| Rabbit polyclonal anti-GFP | Abcam | Ab290 | AB_303395 |
| Rabbit polyclonal anti-glutamate receptor 1 (GluR1) | Abcam | Ab31232 | AB_2113447 |
| Rabbit polyclonal phosphor-GluR1 (Ser845) | Invitrogen | 36-8300 | AB_2533280 |
| Rabbit polyclonal anti-GluR2 (GluA2) | Alomone | AGC-005 | AB_2039881 |
| Mouse monoclonal anti-HA | Abcam | Ab18181 | AB_444303 |
| Rabbit monoclonal anti-HA | Cell signalling | #3724 | AB_1549585 |
| Rabbit monoclonal anti-NMDAR1 (NR1) | Cell Signalling | #5704 | AB_ 1904067 |
| Rabbit polyclonal anti-NMDAR2A (NR2A) | Alomone | AGC-002 | AB_2040025 |
| Rabbit polyclonal anti-NMDAR2B (NR2B) | Alomone | AGC-003 | AB_2040028 |
| Rabbit monoclonal phosphor-STAT3 (Tyr705) | Cell Signalling | #9145 | AB_2491009 |
| Rabbit monoclonal phosphor-STAT3 (Ser 272) | Cell Signalling | #94994 | AB_2800239 |
| Guinea pig polyclonal anti-PSD95 | Synaptic Systems | 124014 | AB_2619800 |
| Goat polyclonal anti-SorCS1 | R&D Systems | AF3457 | AB_2302209 |
| Chicken polyclonal anti-SorCS1 | Aves Labs Inc | 20150729 | N/A |
| Rabbit polyclonal anti-SorCS1(αECD) | Agilent Dako | F7050 | N/A |
| Mouse monoclonal anti-STAT3 | Cell Signalling | #9139 | AB_331757 |
| Rabbit polyclonal anti-Synapsin 1/2 | Synaptic Systems | 106002 | AB_887804 |
| Rabbit monoclonal anti-synaptophysin (D35E4) | Cell Signalling | #5461 | AB_10698743 |
| Goat polyclonal anti-TrkB | R&D Systems | AF1494 | AB_2155264 |
| Donkey polyclonal anti-mouse IgG-A488 | Molecular probes | A-21202 | AB_141607 |
| Donkey polyclonal anti-mouse IgG-A568 | Molecular probes | A10037 | AB_11180865 |
| Donkey polyclonal anti-rabbit IgG-A488 | Molecular probes | A21206 | AB_2535792 |
| Donkey polyclonal anti-rabbit IgG-A568 | Molecular probes | A10042 | AB_2534017 |
| Donkey polyclonal anti-rabbit IgG-A A647 | Molecular probes | A31573 | AB_2536183 |
| Anti-rabbit HRP | Cell signal | 7074 | AB_2099233 |
| Anti-mouse HRP | Agilent Dako | P0260 | AB_2636929 |
| Rabbit anti-goat HRP | Agilent Dako | P0449 | AB_2617143 |

### Immunoprecipitation of murine SorCS1 in cortical brain lysate and supernatant fractions of non-membrane bound proteins

For collecting proteins in cortical lysate, cortices of *Sorcs1^+/+^* and *Sorcs1^D25-28^* mice were lysed in TNE buffer (VWR, 10128-582) including protease inhibitors. Supernatant fraction of non-membrane bound proteins were collected by homogenizing *Sorcs1^+/+^* and *Sorcs1^D25-28^* cortices in Solution A (20 mM Tris-HCl (Sigma-Aldrich, 1185-53-1), 2 mM MgCl (Sigma-Aldrich, M1028), 0.25 M sucrose (Sigma-Aldrich, S0389)). The homogenate was centrifuged at 1,000 × g for 10 minutes, and the supernatant collected, vortexed and then centrifuged at 10,000 × g for 10 minutes, followed by a final ultracentrifugation step at 100,000 × g for 45 minutes using a TLA120 rotor (Beckman). After ultracentrifugation, supernatant containing non-membrane bound proteins was used for immunoprecipitation and immunoblotting. 3 mg (lysate) or 1mg (supernatant) were incubated overnight with 2 μg anti SorCS1 antibody and subsequent immunoprecipitation (as described above). Immunoblotting of eluted reduced samples were performed using homemade 8% Tris Glycine SDS gels. Detection of murine SorCS1 was done using anti-SorCS1 antibody (Table 1).

### Immunocytochemistry

Cultures were fixed in 4% PFA and 4% sucrose for 15 minutes and washed with PBS before blocking non-specific binding and permeabilizing with blocking solution containing 5% donkey serum and 0.3% triton X-100 (Sigma-Aldrich, T8787) for 1 hour at room temperature. Cells were incubated overnight with primary antibodies diluted in 1% blocking solution at 4°C. After washing three time, 5 minutes each time with PBS, the cells were incubated with appropriate secondary antibodies for 2 hours at room temperature. The antibodies used in this study are listed in Table 1. Images were obtained using a Zeiss Axioplan confocal microscope.

### Immunohistochemistry

Animals were perfused with cold PBS followed by 4% PFA. Brains were dissected and post-fixed in 4% PFA for 16 hours and cryoprotected in 30% sucrose before being embedded in OCT and frozen at -20°C overnight. The tissues were serially sectioned on a cryostat at 30 µm in coronal or sagittal plane. The sections were collected and stored in cryoprotectant solution containing 20% glycerine and 1% dimethyl sulfoxide (DMSO; Sigma-Aldrich, D2438). Floating sections were washed with PBS and blocking of non-specific binding and permeabilizing with blocking solution containing 5% donkey serum and 0.3% triton X-100 for 1 hour at room temperature. The sections were then incubated overnight in primary antibodies diluted in 1% blocking solution. After washing three times with PBS, 5 minutes each time, secondary antibodies diluted in 1% blocking solution were added to the sections and incubated for 2 hours at room temperature. The antibodies used in this study are listed in Table 1. Images were obtained using a Zeiss Axioplan confocal microscope.

### Image acquisition

Slide scanner images were obtained using Olympus VS120 driven by Olyvia 3.3 software equipped with objectives 2x, 4x, 10x, 20x, and 40X. Confocal images were obtained with Zeiss LSM780 driven by Zen blue software equipped with objectives 10x 20x, 40x and water immersion 40x. The microscopes are equipped with laser lines at 405, 458, 488 and 514, 561, 594 and 633 nm lasers.

### Quantification and analysis

Quantification of morphology of primary mouse astrocytes was performed by counting the number of astrocytes with stellate morphology(*66*) using ImageJ or by performing sholl analysis (*67*). For human primary astrocytes, the length of the longest branch was measured in ImageJ. For quantifying astrocytes *in vivo*, the percentage area covered by GFAP was measured using ImageJ. Synaptic puncta were counted in ImageJ.

For quantifying western blots bands, the optical density (OD) of the protein of interest was measured and divided by the OD of the loading control.

### Electron microscopy

2-month-old *Sorcs1^+/+^ and Sorcs1^D25-28^* mice were transcardially perfused with 2.5% glutaraldehyde (Sigma-Aldrich, 340855) and 1% paraformaldehyde in 0.1 M phosphate-buffered saline (PBS). Brains were dissected and postfixed in the same fixative for 24 hours at 4°C. Tissue blocks (300 µm) were cut from the prefrontal cortex and processed for transmission electron microscopy (TEM) at EMBION, the Danish National Cryo-EM Facility, Aarhus University. Tissue blocks were washed twice for 10 min in 0.1 M sodium cacodylate buffer (Merck, C0250) and postfixed in 2% osmium tetroxide (Sigma-Aldrich, O5500) in 0.2 M sodium cacodylate buffer for 1 hour at room temperature. Samples were washed three times for 5 minutes in ultrapure Type 1water, stained with 1% uranyl acetate for 70 minutes, and washed again three times for 5 minutes. Samples were dehydrated through a graded ethanol series (50%, 70%, and 90% ethanol, twice for 10 minutes each; 99% ethanol, twice for 15 minutes), followed by two 15-minutes incubations in propylene oxide (Sigma-Aldrich, 540021). Tissue blocks were incubated overnight in a 1:1 mixture of propylene oxide and Epon resin (Polysciences, 02334), followed by incubation in pure Epon resin for 5 to 6 hours, embedded in molds, and polymerized at 60°C for 48 hours. Ultrathin sections (50 nm) were cut using a 45° diamond knife on a Leica UC7 ultramicrotome and collected on 300-mesh copper grids coated with 2% collodion and carbon. Sections were contrasted with uranyl acetate (Polysciences, 21447-25) and lead citrate (Merck, 6080-56-4). Images were acquired using a Tecnai Spirit transmission electron microscope (Thermo Fisher Scientific) operated at 120 kV and equipped with a TVIPS F416 CMOS camera. Synaptic ultrastructure was analyzed manually using ImageJ (NIH). Synapses were identified by the presence of synaptic vesicles and a discernible postsynaptic density (PSD). Synapse number, PSD length, and the number of synaptic vesicles in each vesicle pool were quantified. A total of 39 and 30 images were analyzed from *Sorcs1^+/+^ and Sorcs1^D25-28^* mice, respectively (n = 3 mice per genotype). Measurements were averaged for each animal, with individual animals considered biological replicates. Data are presented as means ± SEM.

### Ca^2+^ imaging

Postnatal day 3 mice of either sex were rapidly decapitated, and the dorsal part of the skull was removed. A 45-degree cut was performed in the rostral direction between the dorsal midline and the lateral edge of each hemisphere. The two brain regions containing the hippocampi and the adjoining entorhinal cortices (ECs) were immersed in ice cold modified Hank’s balanced salt solution (HBSS (ThermoFisher, 14175095): 3.26 mM CaCl_2_ (Merck, C5670), 0.493 mM MgCl_2_, 0.406 mM MgSO_4_ (Sigma-Aldrich, M2634), 5.33 mM KCl (Sigma-Aldrich, 529552), 0.441 mM KH_2_PO_4_ (Sigma-Aldrich, P0662), 4.17 mM NaHCO_3_, 138 mM NaCl, 0.336 mM Na_2_HPO_4_, and 5.56 mM D-glucose) to which additional 5 mM glucose and 2 mM kynurenic acid (Sigma-Aldrich, K3375) were added. The two hippocampi were dissected out together with the ECs and positioned on the cutting plate of a tissue chopper (McIlwain), perpendicularly to the blade. Slices were cut at 400-μm-thick and placed back in cold HBSS solution. Slices with all hippocampal and entorhinal cortical (ECs) regions intact were incubated in the same solution at 4°C for 1 hour. Three to four slices were mounted on the membrane of culture inserts (Millipore) already preincubated with culture medium for 30 minutes at 37°C and 5% CO_2_. Slices were kept in the incubator at 37°C and 5% CO_2_ for 2 days(*68*). Preparation and incubation of slices from *Sorcs1^+/+^ and Sorcs1^Δ25^*^-28^ mice took place simultaneously to avoid variation in *in vitro* conditions. Network activity recordings were performed after 2 days *in vitro*, and slices were loaded with 1 μM cell permeant Ca^2+^ indicator dye Oregon Green 488 BAPTA-1 AM (OGB-1 AM; ThermoFisher, 06807) for 1 hour at 37°C in HBSS with 0.025% pluronic acid (Sigma-Aldrich, PF-127). De-esterification of the dye took place in HBSS for 1 hour at 37°C. Slices were subsequently placed in the recording chamber perfused with HBSS at 37°C. The DG GCs were visually identified and imaged using confocal imaging with a 20x objective on an LSM-780 inverted microscope (Zeiss). Excitation wavelength was set to 488 nm, the field of view to 512 x 512 pixels (472 x 472 μm), and the acquisition rate to 2.5 Hz. Image analysis was performed on recordings corrected for drift artifacts by aligning frames using the enhanced correlation coefficient (ECC) algorithm(*69*). Baseline fluorescence (F_0_) was obtained by applying a moving average filter to the aligned stack. The ΔF/F_0_ stack was generated by subtracting and dividing each frame with its counterpart from the F_0_ stack. GCs were manually selected using ImageJ, and Ca^2+^ transients were automatically detected and assigned to each GC using custom-made MATLAB software. For spiking activity levels, cells with a basal fluorescence higher than 250 were excluded, while for Ca^2+^ spike amplitude evaluation, only cells within the lower half of the 8-bit scale were considered.

### Novel object recognition (NOR)

NOR test was conducted in the arena with Plexiglas walls (40 x 40 x 30 cm). 24 hours after the habituation in the empty arena for 10 min, mice were placed in the arena with two identical objects for 10 min (object familiarization phase). 24 hours after the familiarization phase, mice were placed in the same arena where one of the familiar objects was replaced with a novel object. Interaction time with objects were manually analysed by an experienced observer. Discrimination index for novel object preference was calculated as follows: sniffing time for the novel object/sniffing time for both familiar and novel objects) x100.

### Fear conditioning

Animals were habituated in the fear conditioning chamber prior to receiving three pairs of auditory cues (30 s, 5kHz, 85dB tone), which terminated with an electric foot shock (1 s, 0.7mA). After conditioning, animals were returned to the home cage. Freezing behaviour was measured using the Panlab fear conditioning system (Harvard apparatus, USA).

### Lentivirus vector construction

Mouse SorCS1 (mSorSC1) and eGFP lentiviruses vectors were constructed by vector builder (www.vectorbuilder.com). In brief, eGFP and mSorCS1 was inserted in a mammalian gene expression lentiviral vector (VB210617-1114abq). Both eGFP and mSorCS1 were under Camk2a promoter. The vector carrying SorCS1 had sequence for FLAG inserted. The viruses were produced by vector builder.

### Surgeries and virus injections

Stereotaxic injections into the DG were performed using a stereotaxic frame (Model 940, Kopf). Adult *SorCS1^-/-^* of both sexes were anaesthetized with 1-5% isoflurane and were subcutaneously injected with buprenorphine (0.1 mg/Kg) and metacam (1.5 mg/Kg) for post-operative pain relief. Mice were thermally supported with a feedback-controlled heating pad maintained at 37°C (ThermoStar Homeothermic system, RWD). After incising the scalp over the cranium, a small hole was bored with a microdrill bit, and a beveled glass pipette (Wiretrol II, 5-000-2010, Drummond Scientific Company) filled with the virus to be injected was slowly inserted into a target coordinate. After injecting the virus using a syringe, the pipette was left in place for 3 to 5 minutes before slow retraction. The incision was closed with a nylon suture. The mice were injected bilaterally with 2uL pLV-Camk2a(short)>EGFP (control) or pLV-Camk2a(short)>mSorcs1, 3xFLAG (3.98 x1013 genomic copies per mL) following coordinate, AP:-2, ML: 1.25, DV: -2.2. 6 weeks post injections, animals were subjected to NOR. 4 weeks post NOR, animals were sacrificed for immunohistochemical analysis. All mice included in the study had a post-mortem verification of the viral injection in the DG.

### Astrocytes proteomic analysis

#### Preparation of single cell suspension

Cortices of 2-month-old *Sorcs1^+/+^* and *Sorcs1^Δ25^*^-28^ ^mice^ were dissected and put in digestion buffer containing 1 mg/ml of collagenase/dispase cocktail (Roche, 10269638001) and 0.5 mg/ml DNase I (Roche, 10104159001). Samples were incubated at 37°C for 40 minutes and digestion reaction was stopped by adding 10 mM EDTA (Merck, E6511), pH8. After centrifugation and resuspension, cell suspensions were passed through a nylon mesh (pore size: 70 nm). The cells were washed with 2% FBS in HBSS and resuspended in 37% density gradient medium Percoll (Merck, P1644). The samples were centrifuged to remove the myelin layer and washes in 2% FBS in HBSS. After additional centrifugation, the cell pellets were resuspended in 0.5% BSA in PBS to make single cell suspension.

#### Astrocytes labelling

Cell suspensions were blocked with anti-mouse CD16/32 for 10 minutes at room temperature. The cells were then incubated with phycoerythrin (PE) conjugate ASCA2 antibody and allophycocyanin (APC) conjugated anti-CD45 in bocking solution for 30 minutes on ice in the dark. After addition of 1 ml of 0.5% BSA in PBS, the cells were centrifuged at 300x g at 4°C for 10 minutes. The cell pellet was fixed in 4% PFA for 15 minutes at room temperature. Cell suspension was subsequently centrifuged at 700x g at 4°C for 7 minutes and the pellet was resuspended in 2.5 mM EDTA, 0.5% BSA in PBS.

#### Astrocytes sorting

The sorting of the cells was performed using a 3-laser FACSAria III, equipped with 375 nm, 488 nm, and 633 nm lasers. Debris were removed in a cell gate, then single cells were selected in a forward scatter A versus forward scatter H plot. From live cells, ASCA2 positive cells were selected and sorted from a CD45-APC versus ASCA2-PE plot (Figure S6). The purity above 97% was confirmed using BD FACSDiva 8.0.2 software (https://www.bdbiosciences.com/).

#### Astrocyte proteomics

In preparation of peptides for tandem mass tagging, sorted astrocytes were incubated in 8 M urea solution containing 0.5 µg lys-C (ThermoFisher, 90051) for 4 hours at 30°C, starting with 3, 5 minutes each cycle in a water sonication bath followed by dilution to 1 M urea (Sigma-Aldrich, U5378) by tetraethylammonium bicarbonate (TEAB; Merck, 11268) and incubation overnight at 30°C after additional of 1 µg trypsin. Peptides from individual samples were then labelled with tandem mass tags from a 16-plex Tandem Mass tags (TMTpro) set using the mass tags 127N, 128N, 129N, 130N, 130N and 132N, while a pool of all samples was labelled with mass tag 126 and served as reference channel. Tagged peptides samples were combined, lyophilized, purified, and fractionated by high pH chromatography(*70*). The samples were separated by reverse phase nanoliquid chromatography orbitrap mass tandem mass spectrometry as previously described (*71*), with the exception that the LC gradient was 100 min from 10-14% solvent A (0.1% formic acid (Sigma-Aldrich, F0507)) to 27-32% solvent B (80% acetonitrile (J.T Baker, Gliwice, 75-05-8) in 0.1% formic acid), and the mass spectrometer was equipped with a FAIMS Pro interface (Thermo Fisher Scientific, San Jose, CA, United States), switching between CVs of −50 and −70 V with 2 s cycle time and MSMS resolution was set to 15,000.

Proteome Discoverer software was used to process and quantify the raw data. The Sequest HT search engine was used to search the data. MS accuracy was set to 8 ppm, MSMS accuracy for fragment ion was set to 0.05 Da. Carbamidomethylation at cysteine, TMTpro 16-plex at N-terminal peptides and lysine residues were set as fixed, whereas methionine oxidation, deamidation of asparagine and glutamine and N-terminal acetylation were set as dynamic. Missed cleavages was set to two. Sequest HT searched were performed against Uniprot (https://www.uniprot.org) mouse database (25,252 entries, downloaded 30^th^ September 2024).

#### Pathways analysis

Protein ontology (PO) analysis was carried out using the Ontology tool (http://pantherdb.org/) and plotted in R. Differentially expressed proteins (DEPs) were selected for PO analyses. The total list of protein identified in the biological samples was used as the reference list. PO terms with corrected *P*<0.05 were considered significantly enriched.

### Astrocytes medium proteomics

#### Collection of medium

Mouse astrocytes were cultured as described above. After reaching confluency, the medium was changed to serum-free medium and stimulated with 1 mg SorCS1 for 6 hours. The medium was collected for proteomics.

#### Processing of protein

The media obtained from control and sol-SorCS1 stimulated astrocytes were concentrated in 5 mL 10 kDa cut off filters (Millipore) at 4°C. After concentration of the media the samples were washed on the filters with 500 µL 1% sodium deoxycholate (SDC; Merck, C0250) in 100 mM HEPES, pH 8,2. After washing, the samples were transferred to low binding Eppendorf tubes and reduced with 10 mM DTT for 30 minutes at room temperature. After reduction of the proteins, 20 mM iodoacetamide (Merck, I1149) was added for 30 minutes at room temperature, to block the free cysteines. After alkylation, the proteins were digested using 2% Trypsin (ThermoFisher, 90057) over night at 37 °C. After digestion, the samples were acidified with formic acid (2%) and SDC was precipitated by centrifugation. The supernatant containing the resulting peptides were desalted and concentrated using Poros R3 reversed phase microcolumns and the eluted peptides were lyophilized prior to LC-MS/MS.

#### Liquid chromatography tandem mass spectrometry (LC-MS/MS)

All peptide fractions were analyzed directly using a two-column system on an nEASY-LC system, where the peptides were first loaded onto a home-made precolumn (2 cm) containing ReproSil-Pur 120 C18-AQ, 3 μm (Dr. Maisch GmbH). After washing the pre-column, the peptides were eluted onto a 20 cm × 100 μm inner diameter packed with ReproSil-Pur 120 C18-AQ, 1.9 μm (Dr. Maisch GmbH) into an Orbitrap Exploris 480 MS instrument. The peptides were eluted using increasing solvent B (95% ACN, 0.1% FA) from 2 to 25% in 50 minutes and then from 25 to 40% B for 10 minutes. For each cycle a full MS spectrum was obtained in the mass range of m/z 300–1500 in the Orbitrap with a resolution of 120,000 FWHM, a maximum injection time of 50 ms, and an AGC of 300%. Hereafter, the peptides were automatically selected for MS/MS for a 3 sec cycle time using isolation window of 1.2 Da, HCD with NCE setting at 32, resolution of 30,000 FWHM, AGC target value of 300% and maximum injection time of 100 ms.

#### Protein identification and quantitation

The raw data from the 5 replicates for control and sol-SorCS1 stimulation was uploaded in Proteome Discoverer (version 3.1.0.638) using the SEQUEST search algorithm. The data was searched against the Human uniport protein fasta database (June 2024, 48640 sequences) in SEQUEST with percolator for calculation of FDR (1%) and fixed carbamidomethylation (C) using precursor mass tolerance of 10 ppm and fragment ion mass tolerance of 0.03. The proteins were quantified using label free quantitation using the Minora feature detector in PD using standard settings. Peptides were normalized to the total peptide amount in each raw data file and proteins were quantified based on summed abundance of the peptides. No imputation was applied. P-values and adjusted p-values were calculated using the build in ANOVA test in PD. Data was extracted to excel for further processing.

#### Proteomics data availability

All proteomics data have been deposited on ProteomeXchange via PRODE database with the following accession numbers PXD057421 (for sorted astrocytes proteomics data) and PXD057434 (for astrocytes media proteomics data).

### Statistical Analysis

Statistical analyses were performed using GraphPad Prism version 8.0.0 (GraphPad Software, San Diego, California USA, www.graphpad.com) and Matlab software. Shapiro–Wilk test was used as a normality test and the *F*-test was used to test for equal variances. Statistical comparison between two populations was performed using unpaired two-tailed Student’s *t*-test (normal distributed dataset) with Welch correction (unequal variance dataset) or Mann-Whitney *U* test nonparametric two-tailed test. For more than two normally distributed populations, statistical comparison was performed with the one-way or two-way ANOVA followed by Bonferroni’s multiple comparisons test. Statistical significance was considered at *p*-values < 0.05. Data are presented as mean ± SEM.

### Schematic diagram creation

Schematic illustrations were created in BioRender.com

## Results

### Neuronal SorCS1 secretion is driven by neuronal activity

Given SorCS1 can be shed from transfected CHO-K1 cells by TACE mediated cleavage(*29*), we asked whether the ectodomain may also be cleaved off by neurons when expressed at physiological levels. Due to a lack of specific antibodies for murine SorCS1, we utilized a reporter mouse line that has an HA-tag introduced at the N-terminus of the mature SorCS1(*27*). Anti-HA immunostaining demonstrated SorCS1 expression in several brain regions including cortex and hippocampus where it was present exclusively in mature neurons (fig. S1A and B). Expression was evident as early as postnatal day 0 (P0) but reached its maximum at P14 in both cortex (fig. S1C and D) and hippocampus (fig. S1E and F), suggesting that neuronal maturation and activity increases SorCS1 levels. Notably, two bands were observed of which the upper band corresponds to the full-length receptor and the lower band to the soluble form present in medium of the transfected cells

We then asked whether synaptic activity might trigger SorCS1 shedding. Cortex and hippocampus containing brain slices from the HA-SorCS1 mice were subjected to chemically induced long-term potentiation (cLTP) and sol-SorCS1 in the conditioned media was measured by immunoprecipitation (IP) for the HA-tag followed by western blotting (WB) for SorCS1. Activation of the neurons was validated by determining phosphorylation of GluR1(fig. S2A and B) as previously described(*30*). We found that cLTP robustly increased sol-SorCS1 in the conditioned media compared to unstimulated brain slices, indicating that shedding of SorCS1 is induced by neuronal activity (Fig. 1A).

**Fig. 1:**
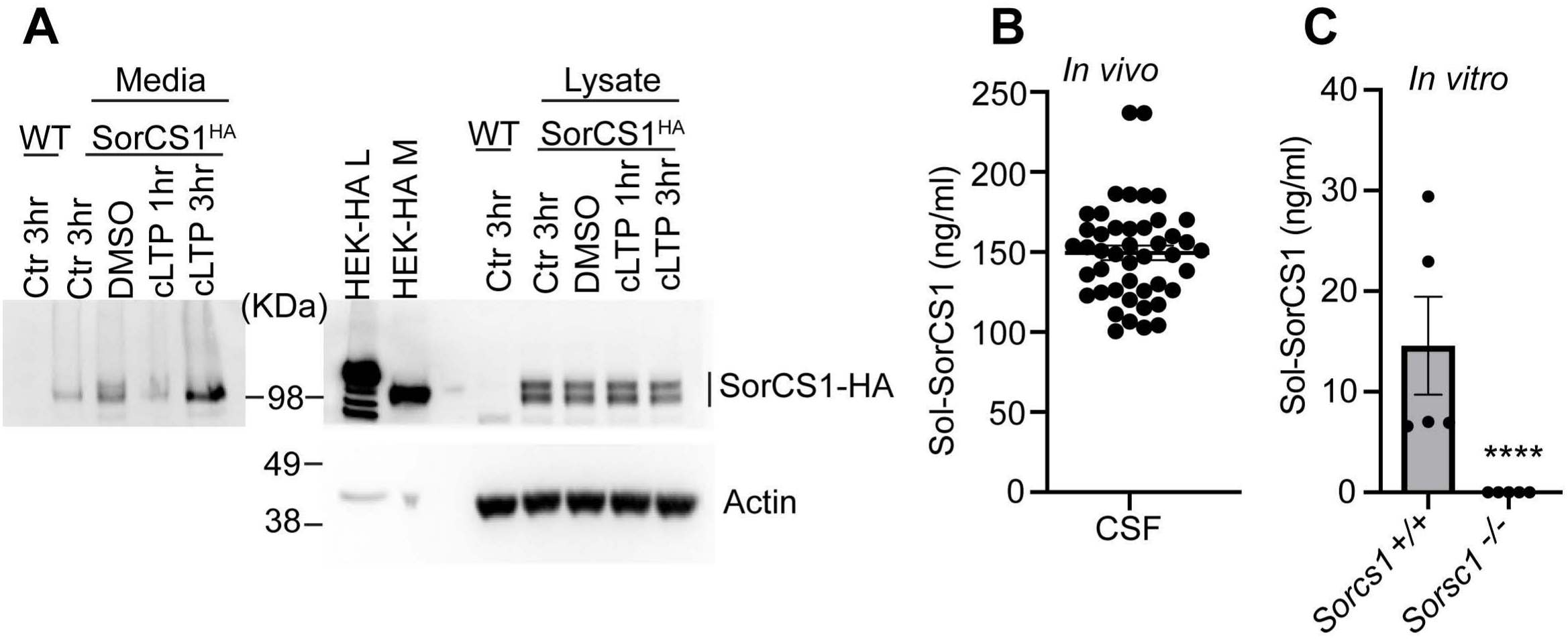
SorCS1 is released into the extracellular compartment in the brain. (A) Immunoblots of SorCS1 in the media and lysate of wild type mouse brain sections stimulated with chemical long-term potentiation (cLTP) reagent. (B) Soluble SorCS1 (sol-SorCS1) in the human (n=39 individuals) cerebral spinal fluid (CSF). (C) Detection of sol-SorCS1 in the medium of human cortical organoids. Data is represented as mean ± s.e.m. Statistical test from one-way ANOVA corrected by turkey’s post hoc test and unpaired, two-tailed t test: *\*\*\*\*p<0.0001*.

To demonstrate that shedding also takes place in humans, we probed for sol-SorCS1 in cerebrospinal fluid (CSF) from healthy individuals. ELISA analysis revealed that SorCS1 is present in CSF at high concentrations (Fig. 1B). To assess whether neurons contribute to this secretion, we measured sol-SorCS1 levels in the culture media of human *Sorcs1^+/+^* and *Sorcs1^-/-^* cerebral organoids grown for 21 days (fig. S3A and B), the developmental stage at which SorCS1 expression peaks in organoids(*28*). As expected, conditioned media from *Sorcs1^+/+^* organoids contained sol-SorCS1, whereas no detectable levels were found in media from *Sorcs1^-/-^* organoids (Fig. 1C).

### Sol-SorCS1 regulates astrocyte morphogenesis

We speculated that sol-SorCS1, released from activated neurons, might signal astrocytes to provide feedback to neurons, thereby influencing synapse structure and neurotransmission. We first cultured primary murine wild type mixed cortical cells (neurons and glial cells) and collected conditioned media (CM) from DMSO control and cultures treated with TAPI, an ADAM17 inhibitor known to block shedding of SorCS1(*29*). CM was then applied to the primary cortical astrocytes cultured for 24 hours. Astrocytes exposed to CM from untreated cultures exhibited increase stellate morphology compared to cells treated with DMSO-treated controls (Fig. 2A and B). In marked contrast, CM from the TAPI-treated cultures did not induce these morphological changes (Fig. 2A and B), suggesting an ADAM17 cleavage product promotes astrocyte morphogenesis. To test whether sol-SorCS1 could account for this effect, the astrocyte cultures were treated with either DMSO, TAPI alone, sol-SorCS1 alone, or TAPI and sol-SorCS1 combined. After 24 hours, TAPI treated astrocytes showed reduced morphological complexity assessed by Sholl analysis, i.e. decreased branching points and length (fig. S4A to D). Importantly, addition of exogenous sol-SorCS1 fully rescued this phenotype. In contrast, sol-SorCS1 alone did not enhance morphology compared to DMSO-treated cultures, suggesting that endogenous sol-SorCS1 levels are adequate for maximal morphogenic response in this assay (fig. S4A to D).

**Fig. 2:**
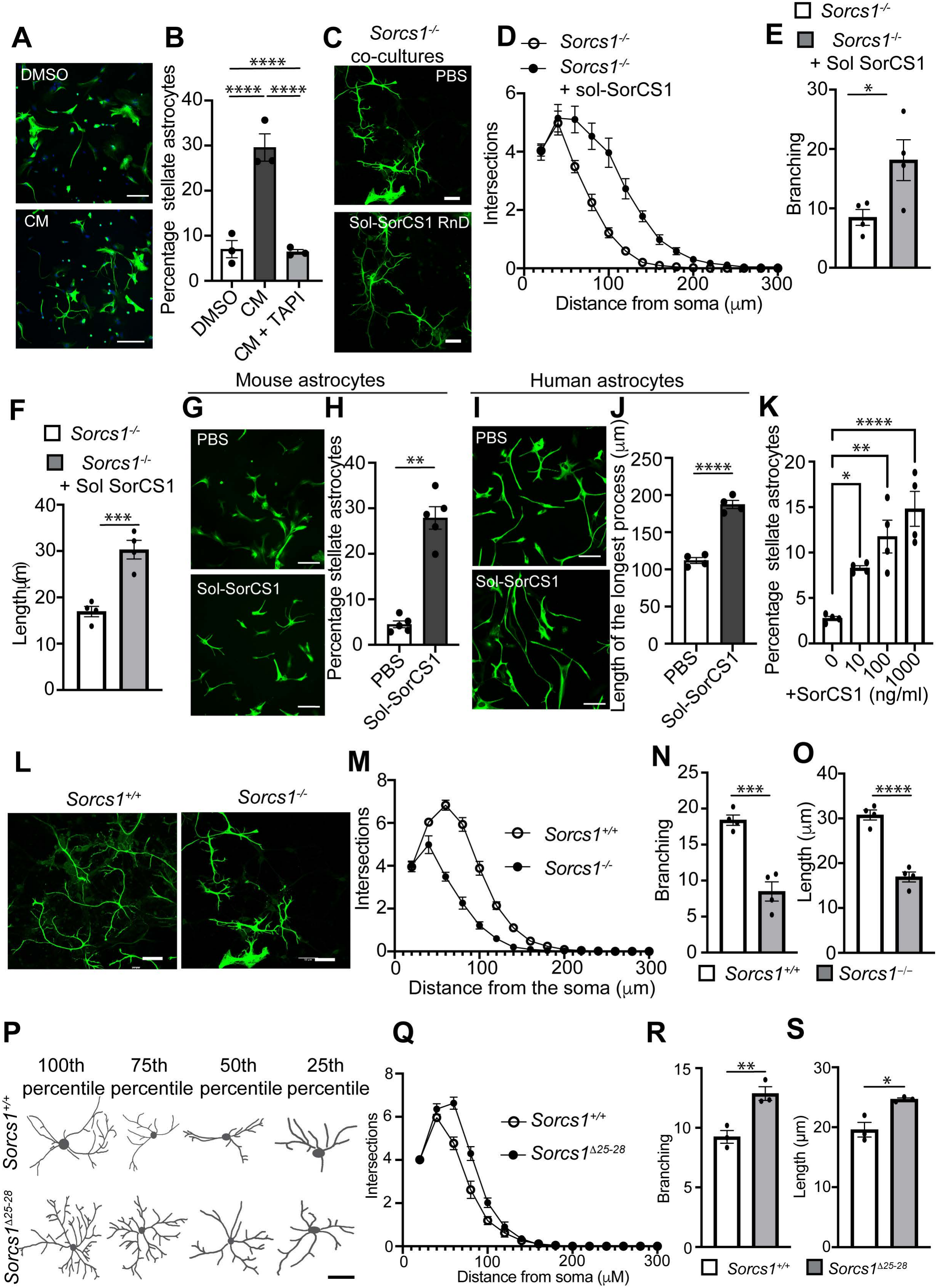
Sol-SorCS1 promotes ramification of astrocytes morphology. (A) Image of representative mouse astrocytes treated with DMSO or neuronal conditional media (CM). (B) Quantification of stellate morphology of astrocytes treated with DMSO, CM or CM and TAPI. (C) Images of representative astrocytes and *SorCS1^-/-^* neurons co-cultures treated with PBS, sol-SorCS1. (D) Sholl profiles of astrocytes treated with PBS or sol-SorCS1. (F and G) Quantification of number of branches (E) and total length (F) of process of astrocytes treated with PBS or sol-SorCS1. (G) Micrographs of representative mouse astrocytes treated with PBS or sol-SorCS1. (H) Quantification of the stellate morphology of mouse astrocytes treated with PBS or sol-SorCS1. (I) Images of representative human astrocytes treated with PBS or sol-SorCS1. (J) Quantification of the length of the longest process of human astrocytes treated with PBS or sol-SorCS1. Scale bars in A, G and I, 20 μm and C, 50 μm. (K) Dose response of sol-SorCS1. (L) Example images of morphology of 14 *days in vitro* (14 DIV) *Sorcs1^+/+^* and *Sorcs1^-/-^* astrocytes. Scale bars, 50 μm. (M) Sholl profiles of 14 DIV *SorCS1^+/+^* and *Sorcs1^-/-^* astrocytes. (N and O) Quantification of number of branches (N) and total length (O) of 14 DIV *Sorcs1^+/+^* and *Sorcs1^-/-^* astrocytes. (P) Camera lucida drawings of neurons that correspond to the 100th, 75th, 50th and 25th percentiles in terms of total neurite length in a series of 115 images of *Sorcs1^+/+^* astrocytes and a series of 76 *Sorcs1^Δ25^*^-28^ astrocytes. Scale bars, 50 μm. (Q) Sholl profiles of 14 DIV *Sorcs1^+/+^* and *Sorcs1^Δ25^*^-28^ astrocytes. (R and S) Quantification of number of branches (R) and total length (S) of 14 DIV *Sorcs1^+/+^* and *Sorcs1^Δ25^*^-28^ astrocytes. Data are represented as mean ± s.e.m. Statistical test from one-way ANOVA corrected by turkey’s post hoc test and unpaired, two-tailed t test: *\*p<0.05, **p<0.01, ***p<0.001, ****p<0.0001*. Representative of 3 or more independent biological experiments or animals per condition.

To exclude any confounding effects of TAPI on the morphogenic activity of sol-SorCS1, we incubated mixed cortical cultures derived from *Sorcs1^-/-^* mice with the soluble receptor. Consistent with previous results, sol-SorCS1 enhanced astrocyte morphology, increasing the number of intersections, branches, and projection lengths (Fig. 2C to F). To demonstrated that additional neuronal signals are not required for the trophic response, sol-SorCS1 was applied to pure primary cultures of murine and human astrocytes. In both species, sol-SorCS1 enhanced astrocyte morphology, indicated by an increased percentage of stellate-shaped cells and greater length of the longest projection (Fig. 2G to J). We further found that 10 ng/ml sol-SorCS1 was sufficient to induce astrocyte morphogenesis in the absence of neurons (Fig. 1K), indicating that the concentrations detected *in vivo* fall within the biologically active range. These findings indicate that sol-SorCS1 is both necessary and sufficient to drive astrocyte complexity.

We then investigated whether endogenously expressed sol-SorCS1 is biologically active by comparing astrocyte morphology in mixed cultures from *Sorcs1^+/+^* and *Sorcs1^−/−^* mice, respectively (Fig. 2L to O). Indeed, wild type astrocytes exhibited a substantially higher degree of complexity than the corresponding knockout cells. To demonstrate this difference was not accounted for by lack of full-length SorCS1 but selectively by the soluble receptor, we took advantage of our recently generated mouse model in which exons 25 to 28, that encode the transmembrane and intracellular domains SorCS1, has been deleted (*Sorcs1^Δ25^*^-28^; Ovesen *et al*., manuscript to be submitted) (fig S5A). A transcript of exon 24 suggested that the extracellular domain (exons 1-24) might be translated. To evaluate this, we performed IP-WB for SorCS1 in cortical extracts from *Sorcs1^+/+^* and the *Sorcs1^Δ25^*^-28^ mice (fig. S5B). As predicted, full-length SorCS1 and sol-SorCS1 were both detected in wild type mice but in the *Sorcs1^Δ25^*^-28^ mutants only the truncated variant was present. Given SorCS1 can form homodimers(*31*), we speculated that in wild type mice sol-SorCS1 might be partially sequestered in intracellular membranes or at the plasmalemma by homodimerization with the transmembrane full-length receptor, resulting in lower levels of diffusible sol-SorCS1. To measure diffusible SorCS1, we made membrane preparations and used the soluble fraction to determine the amount of sol-SorCS1 produced by IP/WB. Diffusible sol-SorCS1 was detected in the supernatant of both wild type *Sorcs1^Δ25^*^-28^ mice but at a higher level in the mutant mouse. We then compared astrocyte complexity in mixed cultures from *Sorcs1^+/+^* and *Sorcs1^Δ25-28^* mice, cultured for 7 days (fig. S5C to F) and 14 days *in vitro* (Fig. 2P to S). Astrocytes from *Sorcs1^Δ25-28^* animals exhibited a higher degree of complexity than the corresponding wild type cells at both time points. These data illustrate that sol-SorCS1 promotes astrocytic growth and maturation through a paracrine signalling mechanism.

### Sol-SorCS1 modulates astrocyte activation and function

We next asked whether sol-SorCS1 can impact astrocytes activation *in vivo*. To test this, we examined by western blotting the levels of the two astrocytic markers GFAP (to determine structural changes) and calcium-binding protein S100β (to assess astrocyte activity), respectively, in cortices and hippocampi of *Sorcs1^+/+^* and *Sorcs1^Δ25-28^* mice. GFAP and S100β protein levels were increased in both brain regions of the *Sorcs1^Δ25-28^* mice (Fig. 3A to C and fig. S6A to D). Notably, GFAP was unaltered in *Sorcs1^-/-^* when compared to *Sorcs1^+/+^* (fig S6A and B), suggesting that neuronal activation and receptor shedding in tranquil wild type mice is insufficient to induce astrocyte differentiation and activation. The upregulation of GFAP and S100β in *Sorcs1^Δ25-28^* mice was accompanied by an increase in stellate astrocytes morphology (Fig. 3D and E, and fig. S6E and F). We next did proteomics of fluorescence-activated cell sorting (FACS)-sorted astrocytes from *Sorcs1^+/+^* (fig. S7A) and *Sorcs^Δ25-28^* (fig. S7B) cortices and subjected the samples to mass spectrometry. We detected 3250 proteins of which, 63 were upregulated and 97 were downregulated (Fig. 3F). Bioinformatic analysis of the associated biological processes revealed that the differentially expressed proteins (DEPs) are primarily involved in metabolic processes, protein transport, and localization, (Fig. 3G), consistent with the trophic function of sol-SorCS1. Cellular components analysis revealed enrichment of in mitochondria, cell projections, and glutaminergic synapse (Fig. 3H), suggesting that sol-SorCS1 may affect the ability astrocytes to influences synapse morphology. Furthermore, the DEPs were involved in small molecule binding, including ATP and ion (Fig. 3I) and engages in protein localization pathways and developmental processes (Fig. 3J) Altogether, these data highlight that sol-SorCS1 may modulate astrocyte activation and growth, their proteostasis and biological functions including synapse remodelling.

**Fig. 3:**
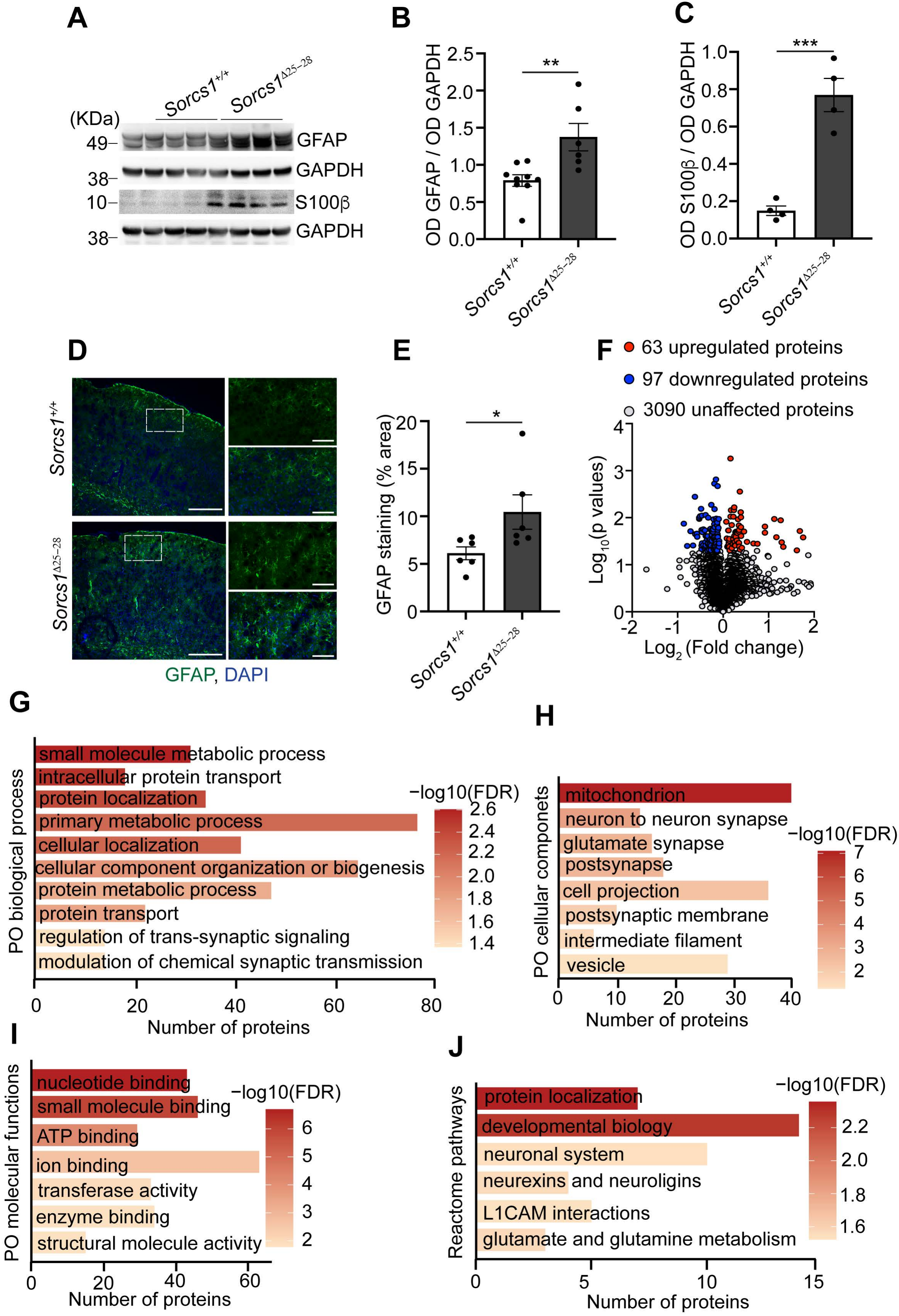
Sol-SorCS1 activates astrocytes. Western blot of *Sorcs1^+/+^* and *Sorcs1^Δ25-28^* cortical lysate probed for GFAP, S100β and GAPDH. (B and C) Quantification of GFAP and S100β protein in the cortex. (D) Representative images of *Sorcs1^+/+^* and *Sorcs1^Δ25-28^* cortices stained with anti-GFAP. Scale bars 200 μm and 100 μm for the inset. (E) Quantification of GFAP area in the cortex of *Sorcs1^+/+^* and *Sorcs1^Δ25-28^.* Data are represented as mean ± s.e.m. Statistical test from one-way ANOVA corrected by turkey’s post hoc test and unpaired, two-tailed t test: *\*p<0.05, **p<0.01, ***p<0.001*. Representative of 4 or more independent biological experiments or animals per condition. (F) Volcano plot displaying significantly differentially upregulated (red) and downregulated (blue) proteins in of *Sorcs1^Δ25-28^* compared to *Sorcs1^+/+^*. (G - J) Selected protein ontology (PO) and biological process (G), cellular components (H), molecular functions (I) and Reactome pathways (J) terms significantly enriched in the data set of differentially expressed proteins in *Sorcs1^Δ25-28^* compared to of *Sorsc1^+/+^*.

### Sol-SorCS1 binds TrkB.T1 to activate the STAT3 pathway in astrocytes

Next, we investigated the signalling mechanisms whereby sol-SorCS1 engages in activation of astrocytes. It was previously shown that SorCS1 can bind TrkB(*32*). Since astrocytes expresses only or nearly exclusively the truncated TrkB.T1 isoform(*33, 34*), we asked whether this variant is responsible for the sol-SorCS1-related phenotypes observed in astrocytes. Using the plasma membrane proteins fraction of primary human astrocytes cultures incubated with sol-SorCS1, we performed IP for SorCS1 and probed for TrkB.T1. The IP/WB analysis revealed that SorCS1 binds to TrkB.T1 on astrocytes (Fig. 4A). The functional consequences of this binding interaction we assessed by treating primary murine astrocytes with either sol-SorCS1 alone, anti-TrkB alone or sol-SorCS1 and anti-TrkB together followed by quantification of their stellate morphology (Fig. 4B and C). Cells treated with sol-SorCS1 responded with an increase in the number of stellate astrocytes as compared to cells treated with control IgG or anti-TrkB IgG. Addition of anti-TrkB did not change the morphology of the astrocytes but strikingly, it fully blocked the effect of sol-SorCS1, demonstrating that binding of sol-SorCS1 to TrkB.T1 is required for the morphogenic effect (Fig. 4B and C). STAT3 signalling induces stellate growth and maturation of astrocytes(*35, 36*). We therefore asked whether activation of STAT3 occurred in sol-SorCS1-treated astrocytes. STAT3 activation entails phosphorylation on either tyrosine 705 (Tyr^705^) or serine 727 (Ser^727^)(*37*). To determine which of these residues are phosphorylated by sol-SorCS1 stimulation, we treated primary murine astrocytes with sol-SorCS1 for 15, 30, 60, or 120 minutes. This treatment increased phosphorylation of Tyr^705^ peaking at 60 minutes but had no effect on Ser^727^ (Fig. 4D to F). We then sought to confirm STAT3 phosphorylation in cortex of *Sorcs1^Δ25-28^* mice *ex vivo*. As predicted, *Sorcs1^Δ25-28^* cortices had increased phosphorylation of Tyr^705^ (Fig. 4G and H), while the Ser^727^ residue phosphorylation was decreased (Fig. 4G and I). Finally, we tested whether blocking STAT3 would inhibit stellate astrocytes morphology. Following treatment of *Sorcs1^+/+^* and *Sorcs1^Δ25-28^* mixed cultures with Stattic, a STAT3 inhibitor, the astrocytes showed less complex morphology as compared to DMSO (a vehicle control) treated cells (Fig. 4J and K). In summary, these data demonstrate that SorCS1 binds to TrkB.T1 on the surface of astrocytes, which triggers activation of the STAT3 pathway and ultimately leads to morphological changes and activation of astrocytes.

**Fig. 4:**
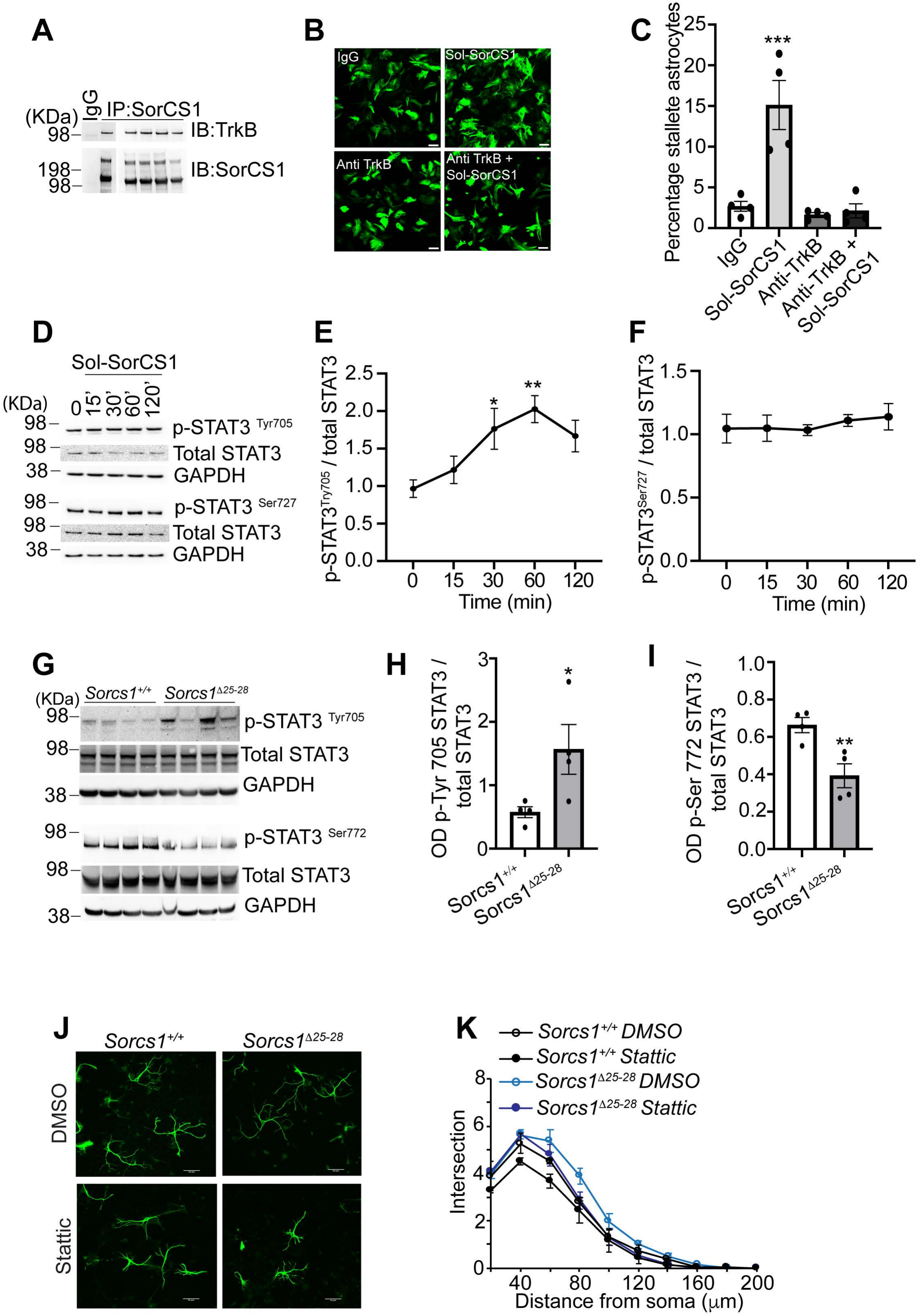
SorCS1 binds to TrkB to activate astrocytes. (A) Western blot of human astrocytes lysate immunoprecipitated for SorCS1 and probed for TrkB and SorCS1. (B and C) Representative images (B) and quantification (C) of mouse astrocytes treated with either IgG, sol-SorCS1, anti-TrkB or sol-SorCS1 plus anti-TrkB. Scale bar 50 μm (D) Western blots probed for phospho-STAT3 (Tyr^705^), phospho-STAT3 (Ser^727^), total STAT3 and GAPDH of lysate of mouse astrocytes untreated or treated with sol-SorCS1 for 15, 30, 60, or 120 minutes. (E and F) Quantification of phospho-STAT3 (Tyr^705^: E) and phospho-STAT3 (Ser^727^: F) of lysate of mouse astrocytes untreated or treated with sol-SorCS1 for 15, 30, 60, or 120 minutes. (G) Immunoblots probed for phospho-STAT3 (Tyr^705^), total STAT3 and GAPDH of *SorCS1^+/+^* and *Sorcs1^Δ25-28^* cortices lysates. (H and I) Quantification of phospho-STAT3 (Tyr^705^: H) and phospho-STAT3 (Ser^727^: I) in *Sorcs1^+/+^* and *Sorcs1^Δ25-28^* cortices. (J) Representative micrographs of *SorCS1^+/+^* and *Sorcs1^Δ25-28^* astrocytes treated with either DMSO (control) or stattic. Scale bar 50 μm. (K) Sholl analysis of *Sorcs1^+/+^* and *Sorcs1^Δ25-28^* astrocytes treated with either DMSO or stattic. Data are represented as mean ± s.e.m. Statistical test from one-way ANOVA corrected by turkey’s post hoc test and unpaired, two-tailed t test: *\*p<0.05, **p<0.01, ***p<0.001*. Representative of 4 or more independent biological experiments or animals per condition.

### Sol-SorCS1-activated astrocytes increase the size of excitatory synapses

To test whether astrocytes activated by sol-SorCS1 influence synaptic structure and function, we examined the expression of the postsynaptic scaffolding protein PSD95 and selected glutamate receptor subunits in isolated cortical and hippocampal synaptosomes from Sorcs1^Δ25-28^ mice. In both brain regions, PSD-95 levels were significantly increases in the *Sorcs1^Δ25-28^* mice (Fig. 5A and B). While GluR1 expression remain unchanged (Fig. 5A and C) GluR2 expression was significantly elevated in both cortex and hippocampus, with a four-fold increase in in the cortex of *Sorcs1^Δ25-28^* mice (Fig 5A and D). GluN2A and GluN2B levels were upregulated 2- to 4-fold in both brain regions, while GluN1 levels remained unchanged (Fig. 5E to H). These findings suggest that sol-SorCS1 may regulate synaptic structure, receptor composition, and functional synaptic properties. To determine whether the observed changes reflect an increase in synapse number, enlargement, or altered morphology of existing synapses, we performed electron microscopy of the prefrontal cortex of *Sorcs1^+/+^* and *Sorcs1^Δ25-28^* mice. We did not observe any differences in synapse numbers between genotypes (Fig. 5I and J). However, *Sorcs1^Δ25-28^* mice exhibited an increased number of presynaptic vesicles (Fig. 5I and K) and elongated postsynaptic densities (Fig. 5A and L), suggesting that excitatory synapse enlargement is likely to underlie the observed increase in neurotransmitter receptor expression.

**Fig. 5.**
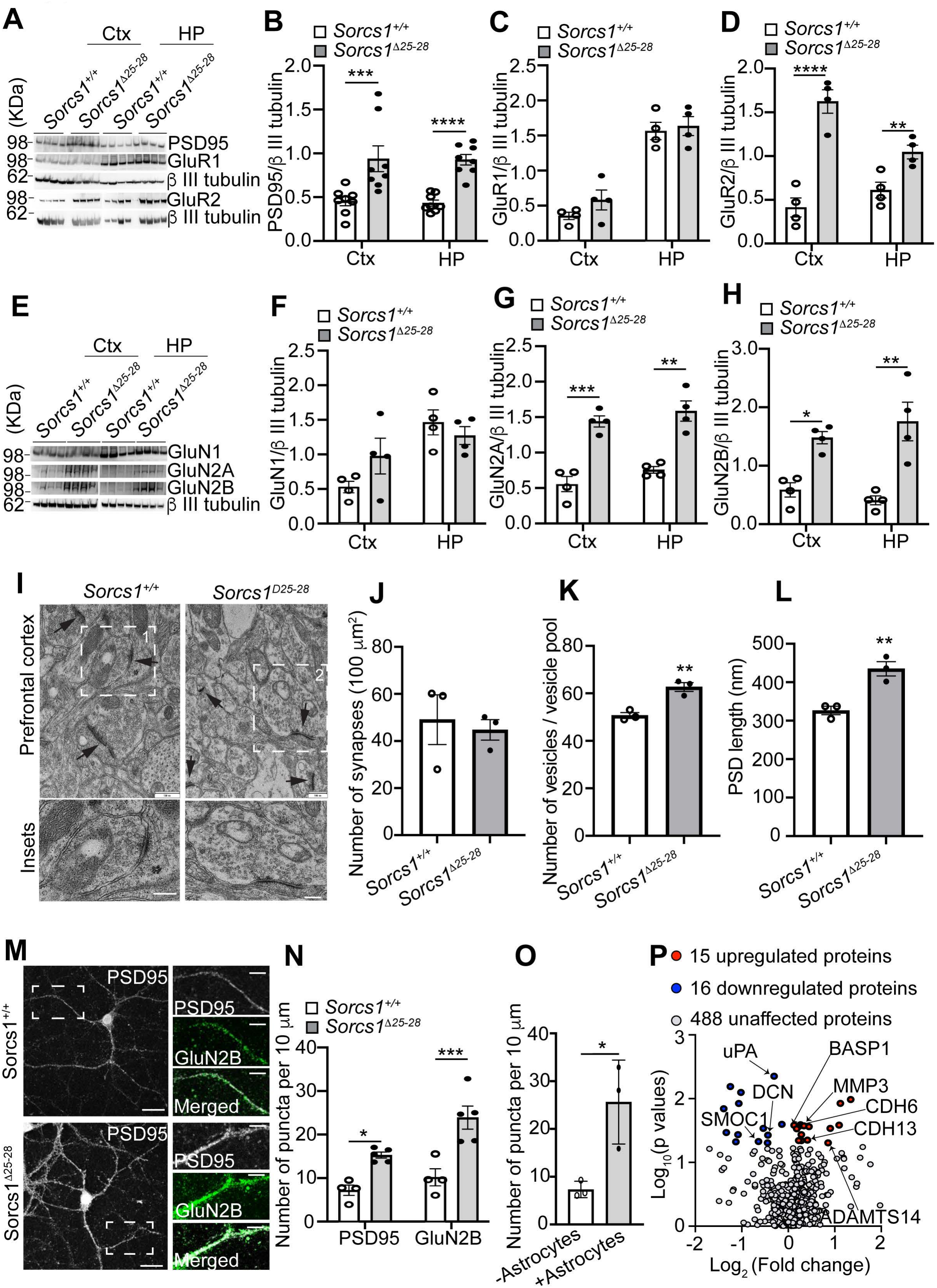
Sol-SorCS1-activated astrocytes increase the size of excitatory synapses by increasing the levels of Ca^2+^ -permeable glutamate receptors. (A) Western blot of PSD95, GluR1, GluR2 and β III tubulin in cortex and hippocampus of *Sorcs1^+/+^* and *Sorcs1^Δ25-28^*. (B-D) Quantification of PSD95 (B), GluR1 (C) and GluR2 (D) in *Sorcs1^+/+^* and *Sorcs1^Δ25-28^* cortices and hippocampi. (E) Immunoblots probed for GluN1, GluN2A, GluN2B and β III tubulin. (F-H) Quantification of GluN1 (F), GluN2A (G) and GluN2B (H) protein levels in cortex and hippocampi from *Sorcs1^+/+^* and *Sorcs1^Δ25-28^* mice. (I) Examples of electron microscopy images from *Sorcs1^+/+^* and *Sorcs1^Δ25-28^* prefrontal cortex (PFC). Scale bar, 500 nm (J-L) Quantification of synapses (J), pre-synaptic vesicles (K) and PDS length (L) in Sorcs*1^+/+^* and *Sorcs1^Δ25-28^* PFC. (M) Micrographs of *Sorcs1^+/+^* and *Sorcs1^Δ25-28^* cortical mixed neurons and glial cells cultures stained with anti-PSD95 and anti-GluN2B. scale bars, 20 µm and 5µm for the inset. (N) Quantification of PSD95 and GluN2B puncta in *Sorcs1^+/+^* and *Sorcs1^Δ25-28^* cortical mixed cultures. (O) Quantification of GluN2B puncta in wildtype neurons grown with or without astrocytes. Data are represented as mean ± s.e.m. Statistical test from one-way ANOVA corrected by turkey’s post hoc test and unpaired, two-tailed t test: *\*p<0.05, **p<0.01, ***p<0.001, ****p<0.0001*. Representative of 3 or more independent biological experiments or animals per condition. (P) Volcano plot displaying significantly differentially upregulated (red) and downregulated (blue) proteins in of astrocytes treated with sol-SorCS1 compared to controls.

To test whether sol-SorCS1-activated astrocytes are responsible for the increased expression of synaptic glutamate receptors, we generated mixed cortical cultures from *SorCS1^+/+^* and *Sorcs1^Δ25-28^* mice and quantified PSD95 and GluN2B puncta at day 14. As expected, both PSD95 and GluN2B expression levels were elevated in the *Sorcs1^Δ25-28^* neurons (Fig. 5M and N). To directly assess astrocyte contribution, neuron-astrocyte co-cultures from wild type mice were treated with AraC at day 10 for 48 hours to deplete astrocyte (fig S8), after which naïve, untreated astrocytes were reintroduced. This replenishment led to robust increase in GluN2B puncta (Fig 5O), indicating that astrocytes promote GluN2B expression at synapses.

Astrocytes secrete a variety of molecules that modulate synaptic structure and function (*6, 14*). We therefore asked which set of proteins are released by sol-SorCS1-activated astrocytes that could feedback onto neurons to influence synaptic architecture. Comparing conditioned media from astrocytes cultured in absence or presence of sol-SorCS1, respectively, we identified by mass spectrometry analysis, 519 secreted proteins in astrocyte media, 16 of these were upregulated and 15 were downregulated by sol-SorCS1 (Fig. 5P). *In silico* analysis, showed that five of the upregulated (ADAM metallopeptidase with thrombospondin type 1 motif 14 (ADAMTS14), brain acid soluble protein 1 (BASP1), cadherin-6 (CDH6), cadherin-13 (CDH13) and matrix metalloproteinase-3 (MMP3)) and three of the downregulated proteins (urokinase-type plasminogen activator (uPA), decorin (DCN) and secreted protein acidic and rich in cysteine (SPARC)-related modular calcium binding protein 1(SMOC1)) have previously been implicated in the modulation of synapses biology (Fig. 5P)(*38–42*). More specifically, the upregulated proteins, identified here, regulate the structural dynamics of synapses and their protein composition, while the downregulated proteins regulate the number of synapses. These findings suggest that sol-SorCS1, activates specific programs in astrocytes to modulate synaptic morphology and glutamate receptor subunit composition without promoting the number of synapses. Taken together, our data demonstrate that sol-SorCS1-activated astrocytes secrete an ensemble of proteins that enlarges synapses leading to an increase in synaptic expression of GluR2 and GluN2A and -B.

### Spontaneous network activity in the dentate gyrus highlights robust firing in the Sorcs*1^Δ25^*^-28^ granule cells

Having observed important changes in the synapse size and receptor composition, we subsequently investigated the implication of sol-SorCS1 for network activity. Dentate gyrus granule cells (DG GCs) and the local inhibitory network determine how efficiently and reliably information reaching the hippocampus is further processed. We therefore explored whether the changes we observed *in vitro,* and *ex vivo* would affect the firing properties of GCs integrated in their local network and receiving inputs from the spontaneously active entorhinal cells. In postnatal day 3 (P3) slices, spontaneous GC global Ca^2+^ signals were recorded over a large area of the DG (Fig. 6A and B). The frequency of Ca^2+^ events was similar between *Sorcs1^+/+^*(1.15 ± 0.03/min; n = 1245 cells) and *Sorcs1^Δ25^*^-28^ (1.11 ± 0.04/min; n = 813 cells) GCs (Fig. 6C). This finding suggests that the threshold for intrinsic cellular excitability is unchanged. Although GCs or the network were not more excitable, we found that approximately 80% of *Sorcs1^Δ25^*^-28^ cells had larger Ca^2+^ spikes compared to *Sorcs1^+/+^* cells (Fig. 6D). Therefore, the average amplitude of Ca^2+^ spikes was significantly increased by around 25% in the *SorCS1^Δ25^*^-28^ GCs (1.25 ± 0.04, normalized to *SorCS1^+/+^*; n = 363 cells) compared to *SorCS1^+/+^* (1 ± 0.02; n = 553 cells) (Fig. 6E). These findings illustrate that although sol-SorCS1 did not induce changes in GC activity levels, the significant changes in the amplitude of Ca^2+^ spikes indicate that the input GCs receive is stronger, either because of more action potentials reaching the presynaptic terminals or by stronger excitatory synapses.

**Fig. 6.**
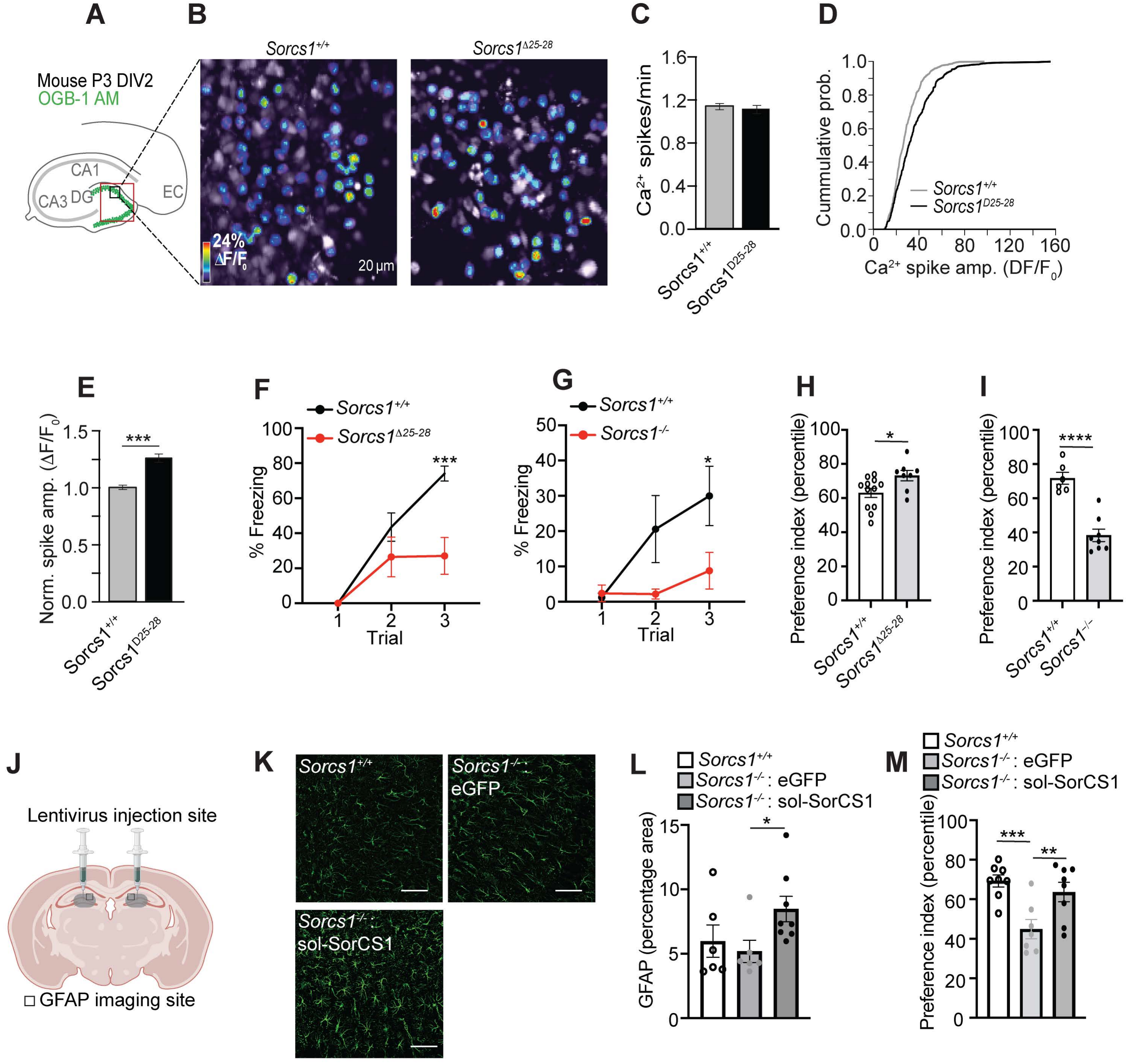
Sol-SorCS1 strengthens granule cell activation and rescues behavioural phenotype in *Sorcs1^-/-^.* (A) Illustration of a transverse P3 mouse slice comprising the hippocampus and the entorhinal cortex (EC), cultured for 2 days *in vitro*. Dentate gyrus (DG) granule cells (GCs), sparsely loaded with a Ca^2+^ indicator dye (OGB-1 AM), were imaged across a large area (472 x 472 μm; red square). (B) Sections of the DG (block square in A) displaying representative spontaneous Ca^2+^ global events in *Sorcs1^+/+^*and *Sorcs1^Δ25-28^* slices. Ca^2+^ dye fluorescence increases upon cellular activity are represented as overlay. (C) Comparison for Ca^2+^ spike frequency between *Sorcs1^+/+^* (n = 1254 cells, from 4 slices, 3 mice) and *Sorcs1^Δ25-28^* (n = 813 cells, from 4 slices, 2 mice) GCs displaying similar levels of cellular spontaneous activity (non-parametric permutation test). (D) Cumulative plot of average frequencies per cell. (E) Normalized Ca^2+^ spike amplitudes, illustrating that *Sorcs1^Δ25-28^* GCs have significantly larger spikes compared to *Sorcs1^+/+^* DG, (***p < 0.001; non-parametric permutation test). Data is represented as mean ± s.e.m. (F and G) Associative fear learning of *Sorcs1^Δ25-28^* (F) and *Sorcs1^-/-^*(G) compared to *Sorcs1^+/+^* mice during fear conditioning. (H) Relative preference of *Sorcs1^+/+^* and *Sorcs1^Δ25-28^* mice for novel object measured by a preference index. (I) Relative preference of *Sorcs1^+/+^* and *Sorcs1^-/-^* mice for novel object measured by preference index. (J) Schematic of viral injection site. (K) Representative images of *Sorcs1^+/+^, Sorcs1^-/-^*; eGFP and *Sorcs1^-/-^*; sol-SorCS1 hippocampal GFAP stained astrocytes. (L) Quantification of GFAP area in the hippocampi of *Sorcs1^+/+^*, *Sorcs1^-/-^; eGFP and Sorcs1^-/-^; sol-SorCS1* CA1 astrocytes. (M) Relative preference of *Sorcs1^+/+^, Sorcs1^-/-^*; eGFP and *Sorcs1^-/-^*; sol-SorCS1 mice for novel object measured by preferential index. Data are represented as mean ± s.e.m. Statistical test from one-way ANOVA corrected by turkey’s post hoc test and unpaired, two-tailed t test: *\*p<0.05, **p<0.01, ***p<0.001, ****p<0.0001*.

### Sol-SorCS1 regulates cognitive modalities

The molecular and structural changes in the synaptic organisation and altered Ca^2+^ spike activity in the DG of *Sorcs1^D25^*^-28^ mice, suggest a role for sol-SorCS1 in regulating behaviours such as cognitive functions. To test this hypothesis, we studied associative fear learning and memory, recognition memory in *Sorcs1^+/+^*, *Sorcs1^D25^*^-28^ and *Sorcs1^-/-^* mice. Mice were subjected to fear conditioning task, in which a conditioned stimulus, a tone, is paired with an aversive stimulus, a mild foot shock. During three consecutive training sessions in day one, both *Sorcs1^D25^*^-28^ and *Sorcs1^-/-^* mice were substantially reduced in fear learning compared to wild type mice as measured by their freezing time (Fig. 6F and G). This suggests that both full-length and sol-SorCS1 is required for this specific cognitive function. In the novel object recognition (NOR) test, mice are presented with two identical objects during the training session. On the test day, one of the objects is exchanged with a novel object, and the preference for the novel object is scored. We found that *Sorcs1^Δ25^*^-28^ animals had a better recognition memory than *Sorcs1^+/+^* mice as assessed by a higher preference index for the novel object (Fig. 6H). This observation contrasted with the finding in *Sorcs1^-/-^* mice that showed a lower novel object preference (Fig. 6I). Because of *Sorcs1^Δ25^*^-28^ and *Sorcs1^-/-^* mice both lack full-length, but *Sorcs1^Δ25^*^-28^ animals retain expression of soluble ectodomain, this experiment suggested sol-SorCS1 acts as a regulator specifically of recognition memory. Encouraged by these results, we investigated whether the impaired memory in *Sorcs1^-/-^* mice could be rescued by bilaterally injecting a lentivirus encoding sol-SorCS1 (amino acids 1–1089) fused to a FLAG tag into the dentate gyrus (Fig. 6J). Injection of an eGFP-encoding lentivirus served as a negative control. Post-mortem analysis was done to validate the induced expression of sol-SorCS1 and consequential activation of astrocytes. While expression of eGFP clearly marked cell somas, the expression pattern of sol-SorCS1 appeared diffuse (Fig. S9), suggesting that it had been expressed and secreted into the extracellular space. Astrocyte activation was evaluated by measuring GFAP immunoreactivity. Hippocampi from animals injected with sol-SorCS1 lentivirus exhibited stronger staining for GFAP and the astrocytes presented with a more stellate morphology (Fig. 6K and L), indicating they had been activated by sol-SorCS1. Finally, we evaluated recognition memory in these animals using NOR test. Strikingly, treatment with sol-SorCS1 was able to rescue the impaired memory in *Sorcs1^-/-^* mice (Fig. 6M). Taken together, these data demonstrate that sol-SorCS1 can activate astrocytes to shape the performance of specific cognitive modalities

## Discussion

Although many glia-derived signaling molecules influencing neuronal function have been identified, it remains unclear how a limited set of neuron-derived cues, such as neurotransmitters, ATP, lactate and BDNF, can instruct astrocytes to secrete distinct and complex ensembles of synaptotrophic factors that enable behavioral selectivity(*43*) (*44*). Here, we demonstrate that the neuron-derived protein sol-SorCS1 activates astrocytes, which in turn release a suite of synaptotrophic proteins that feed back onto neurons to modulate synaptic programs. We report four major findings. First, SorCS1 is neuronally expressed and shed upon activation. Second, the soluble SorCS1 binds to TrkB.T1 on astrocytes, activating STAT3 signaling, which alters astrocyte morphology and protein expression. Third, the activated astrocytes secrete sets of proteins that enhance glutamatergic synapses by enlarging the postsynaptic compartment, increasing presynaptic vesicle number, and elevating postsynaptic expression of specific glutamate receptor subunits. Fourth, this enhances the amplitude of Ca²⁺ spikes in granule cells, consistent with stronger synapses, and reinforces specific cognitive behaviours.

SorCS1 expression is significantly upregulated throughout the hippocampus in response to kainic acid-induced synaptic activation (*45*) Moreover, in granule cells of the DG, SorCS1 has been implicated in the encoding of contextual fear memories. Hence, during the phase of memory-encoding when engram cells consolidate, SorCS1 transcripts are upregulated by more than 200-fold(*46*). We find that neuronal activity also induces shedding of SorCS1, mediated by ADAM17 as previously shown in CHO-K1 cells (*29*), which in turn, increases neuronal activity, forming a feed-forward loop. This function is distinct from that of other neuronal ADAM17 substrates that activate astrocytes (e.g. TNF-α, IL-6R, TGF-α, and HB-EGF)(*47*), which typically lead to proinflammatory signaling, proliferation, gliosis and other injury responses.

Our results show that sol-SorCS1 binds to TrkB.T1, consistent with a previous study demonstrating an interaction between SorCS1 and TrkB (*32*). In earlier work, we also showed that the SorCS1 paralogues SorCS2, expressed in neurons, binds TrkB in an activity-dependent manner, facilitating its translocation to postsynaptic densities for BDNF-induced long-term potentiation(*48*). Strikingly this interaction was enhanced two-fold by BDNF, demonstating the formation of trimeric complex(*49*). It is therefore plausible that sol-SorCS1 may similarly increase BDNF binding and signaling by TrkB.T1.

Astrocyte morphogenesis depends on BDNF signaling via the truncated TrkB.T1 receptor and is linked to activation of the STAT3 pathway(*33, 35, 36*). In glioma cells TrkB.T1 influences STAT3 signaling, although the precise molecular mechanism remains unclear(*50*). Based on our findings, we propose that binding of sol-SorCS1 to TrkB.T1 facilitates the release of intracellular Ca²⁺ stores through TrkB.T1-mediated signaling, as previously suggested (*34, 51, 52*), ultimately leading to activation of the STAT3 pathway (*53*). Phosphorylation of Tyr^705^ is a key event in STAT3 transcriptional activation and has been shown to increase GFAP expression (*54*), consistent with our findings (*55*). In astrocytes, STAT3 functions as a critical regulator of differentiation and maturation (*35*), suggesting that sol-SorCS1–TrkB.T1 signaling may play a pivotal role in astrocyte development and plasticity.

Mass spectrometry analysis of astrocytic media showed an increase in secretion of the members of cadherin protein family from astrocytes stimulated with sol-SorCS1. These data are in accordance with previous findings, demonstrating that cadherins regulate synapses by interacting with synaptic organisers(*56*). Notably, we also found that three synapse modulatory proteins, uPA, DCN and SMOC1, were decreased. These proteins are known to facilitate formation of new synapses, rather in their growth, during development(*39, 40*) and in the diseased brain (*41, 42*). Since we did not observe an increase in synapses, but rather an increase in their size and glutamatergic receptor subunit content, we propose that neurons use sol-SorCS1 to instruct astrocytes to enlarge excitatory synapses.

In addition to enlarged synapses and altered glutamate receptor subunit composition, we found that GC activity in the developing hippocampus is more robust in slices from *Sorcs1^Δ25^*^-28^ mouse compared to those from *Sorcs1^+/+^* controls. Although the frequency of somatic Ca²⁺ events remain unchanged, their amplitude is significantly increased. This suggests that the threshold for neuronal firing is not altered; rather, each activation event in *Sorcs1^Δ25^*^-28^ GCs elicits a stronger response. The presence of larger excitatory of Ca^2+^ spikes indicating enhances dendritic input, are compatible with stronger excitatory synapses.

In addition to TrkB.T1, the extracellular domain of SorCS1 can also bind Nrxn 1/2, Nlgn 1/3, and the AMPA receptor subunit, GluR2(*32*). In neurons full-length SorCS1 promotes the surface expression and synaptic abundance of these proteins. For Nrxn in particular, this effect is mediated through a complex trafficking pathway involving sorting to dendritic endosomes, which subsequently support their anterograde transport along axons(*27, 32*). Accordingly, SorCS1 deficiency leads to reduced glutamatergic synaptic transmission(*32*). Notably, Nrxn 1/2, Nlgn 1/3(*57*), and GluR2(*58*) are also expressed in astrocytes where they support synapse complexity, functionality and neuronal communication through contact-dependent signaling, and glutamate signaling. It is tempting to speculate that sol-SorCS1 may engage these proteins too, and similar BDNF signaling by TrkB.T1, modify their activities. This would suggest a pleiotropic role for sol-SorCS1 in promoting astrocyte stellate morphology and regulating the ensemble of proteins secreted in response to TrkB.T1 activation. Such a complex interplay may explain the observation that astrocyte-specific inactivation of TrkB.T1 during postnatal cortical development, in addition to impairing astrocyte-synapse interactions, results in a reduced number of excitatory synapses(*59*), which is unaltered in our Sorcs1^Δ25-28^ mice.

Notably, we find that sol-SorCS1 also upregulates GluR2, GluN2A and B in neurons, proteins that are also induced by full-length SorCS1. Hence, the relative expression between full-length SorCS1 in neurons, their state of activation and shedding may in an intricate manner control astrocyte-neuron communication and provide a feed-forward loop. Given neurons and astrocytes can be different across brain regions(*60*) and even between their neighbours within the same brain(*61*), stimulation with sol-SorCS1 may result in distinct molecular and cellular outcomes, further increasing the complexity by which SorCS1 modifies astrocyte-neuron communication. In addition, the ratio between full-length SorCS1 and shedding to generate sol-SorCS1 may vary between neurons and impact astrocytes differently, which may explain why certain cognitive functions are controlled by full-length SorCS1 (fear learning) whereas as others (NOR) are reliant specifically on the soluble variant.

It remains an open question whether sol-SorCS1 acts acutely or functions more gradually as a synaptic rheostat, modulating synaptic structure over extended time periods. To the best of our knowledge, this study is the first to describe specific functions of a full-length and activity controlled shed receptor to modulate signaling, synaptic programs and specify behaviours. Overall, this work provides new insights into the molecular mechanisms underlying astrocyte-mediated synaptic growth and may have implications for understanding disorders characterized by cognitive dysfunction, as well as for developing potential therapeutic strategies.

## Acknowledgments

The authors would like to thank Maria Udengaard Vendelbo, Benedicte Vestergaard and Susanne Schouboe Sjørgaard and Pia Bomholt Jensen for technical support. We also thank Dr. Hans Brændgaard, Professor Poul Henning Jensen for providing reagents. The authors also acknowledge the support from the Danish National cryo-EM Facility—EMBION, Aarhus Denmark.

## Author contribution

Conceptualization: L.K.,; project design: L.K., and A.N.,; investigations: L.K., D.P., D.N., E.T.H.J., P.L.O., K.M.J.S., P.B., F.F., A.C.U., P.B., A.K.G.J., A.T., S.L.W.O., S.S.N., N.F., P.B.J., M.R.L., H.C.B. and V.M.; Formal analysis: L.K., D.P., N.D., E.T.H.J., P.B., A.C.U., M.R.L.,H.C.B. and V.M.; recourses: T.B., E.M.F., J.D.W., M.D., G.H. and T.W.; visualization: L.K., D.P. and D.N.; writing -original draft: L.K., writing -review& editing A.N. and L.K. with input from all the authors, supervision: A.N. and L.K.; funding acquisition: A.N.

---

**Fig. S1.**
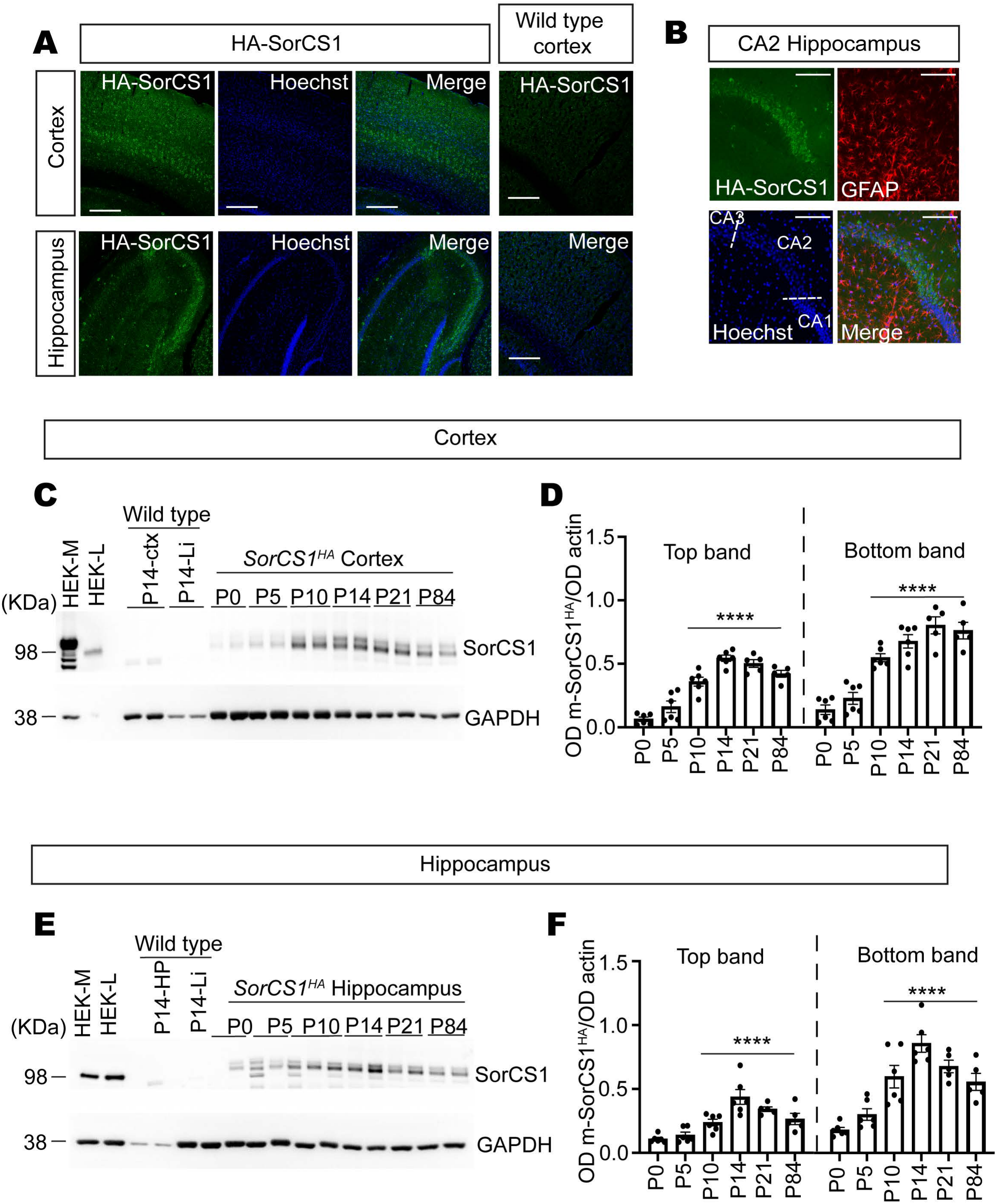
SorCS1 is expressed by neurons in adult brain. (A) Images showing expression of SorCS1 in all layers of cortex and CA2 and CA3 region of hippocampus of adult mice. Scale bar, 200 μm. (B) Images showing absence of SorCS1 immunoreactivity in GFAP labelled astrocytes in CA2. Scale bars, 100μm. (C) Western blots showing age-dependent expression SorCS1 in cortices from wild type mice. Abbreviations: HEK-M, media from HEK cells; HEK-L, HEK cells lysate, P14-Li, P14 liver. (D) Quantification of full length (top band) and soluble (bottom band) SorCS1 protein in mouse cortex. (E) Western blots showing age-dependent expression SorCS1 in hippocampi from wild type mice. (F) Quantification of full length (top band) and soluble (bottom band) SorCS1 protein in mouse cortex. Data are represented as mean ± s.e.m. Statistical test from one-way ANOVA corrected by turkey’s post hoc test: *\*\*\*\*p<0.0001*.

**Fig. S2.**
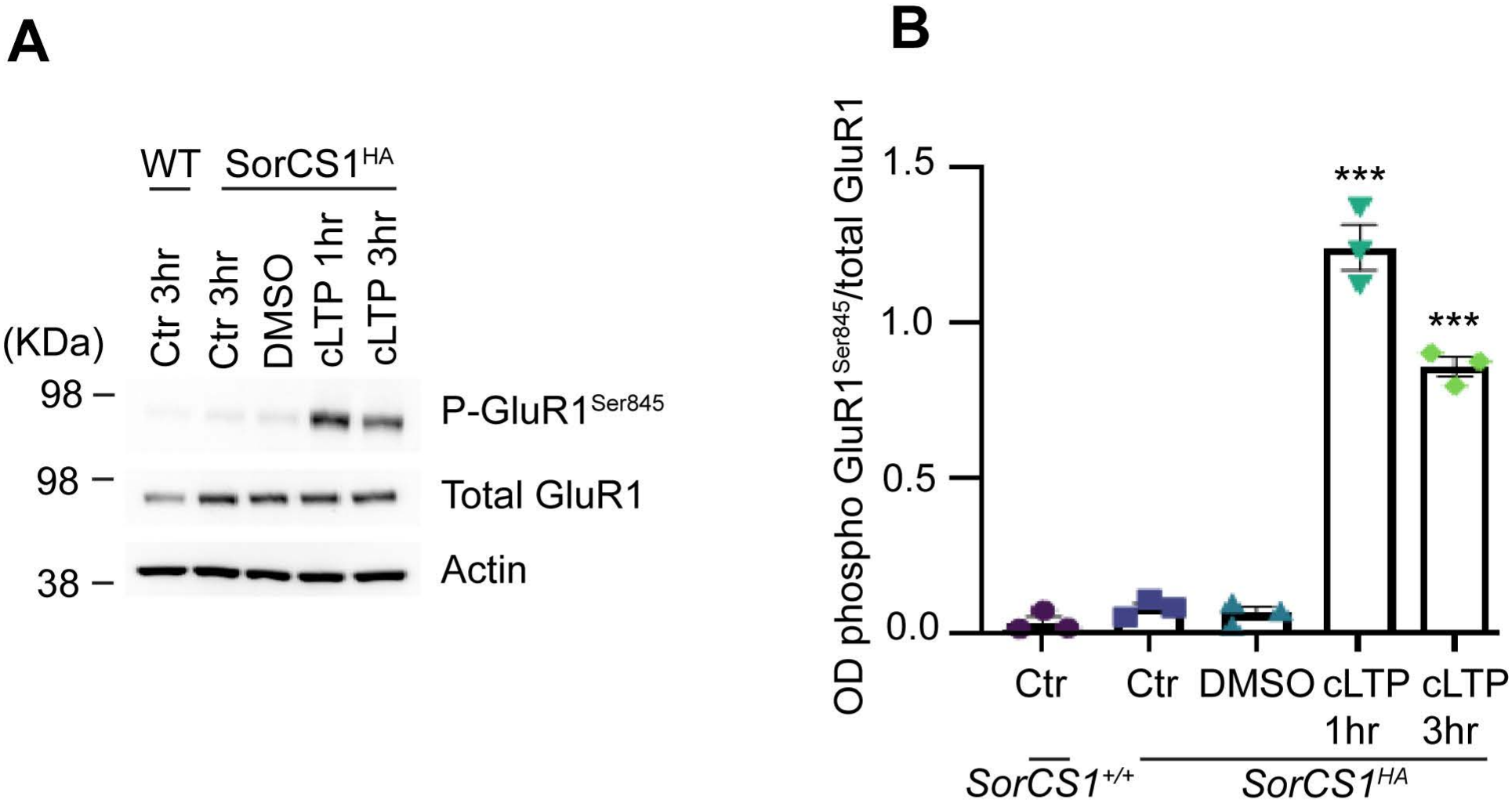
cLTP increases neuronal activity. (A and B) Immunoblots (A) quantification (B) of cerebral slices showing increase in phosphorylation of GluR1 on serin 845 upon stimulation with cLTP. Data are represented as mean ± s.e.m. Statistical test from one-way ANOVA corrected by turkey’s post hoc test: *\*\*\*p<0.001*.

**Fig. S3.**
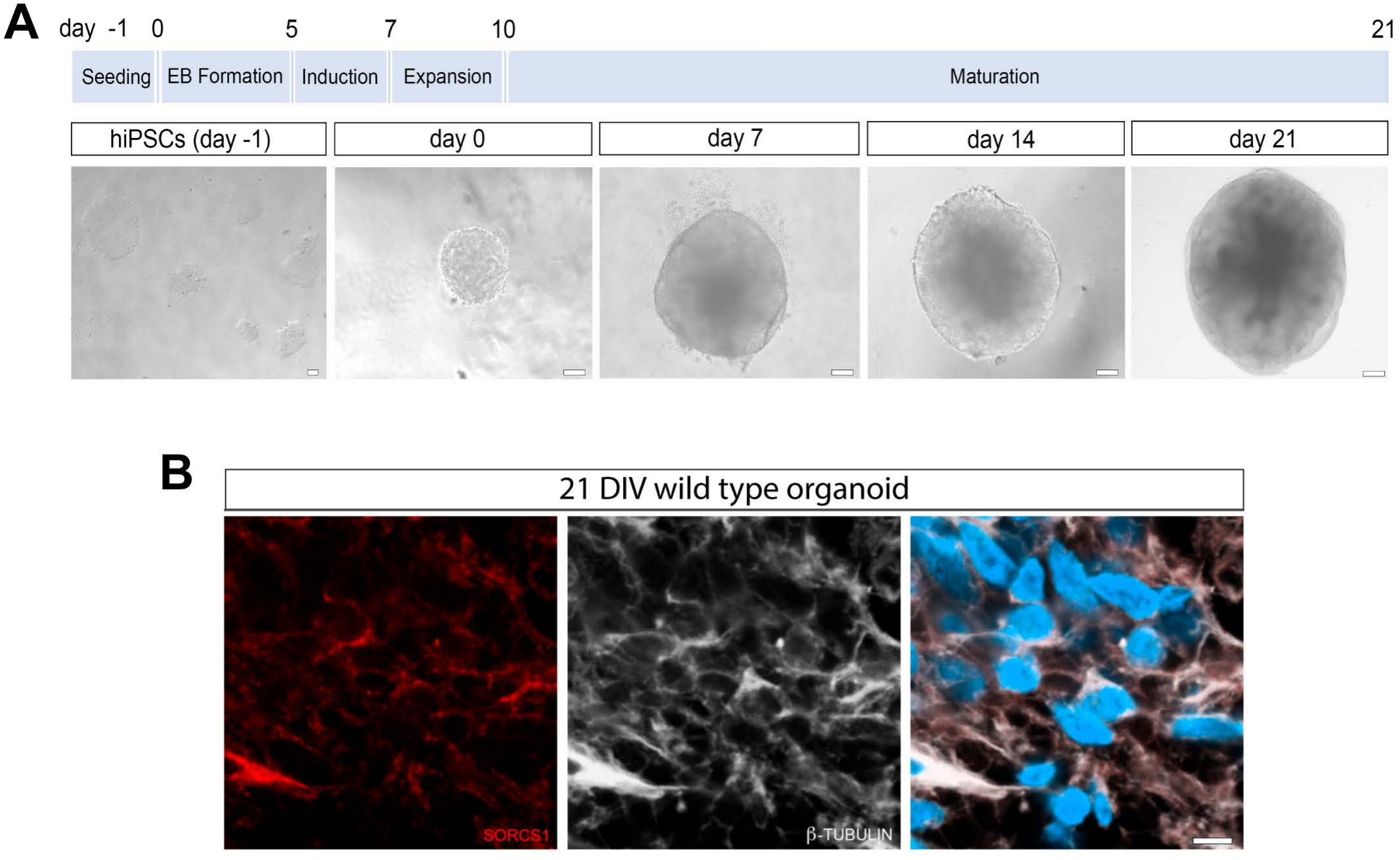
SorCS1 expression in human cortical organoids. (A) Human cerebral organoids differentiation timeline. The brightfield images below the timeline show the human induced pluripotent stem cells (hiPSCs) on the left, and cerebral organoids at specific time points (day 0, day 7, day 14 and day 21) during the differentiation. EB: embryoid body. Scale bars: 100 μm. (B) Expression of SorCS1 in cerebral organoids at day 21 of differentiation. Images show marker expression of SorCS1(red) and β-tubulin (white) in the cells. Merged images are shown on the right panel with DAPI counterstain. Scale bar, 5 μm.

**Fig. S4.**
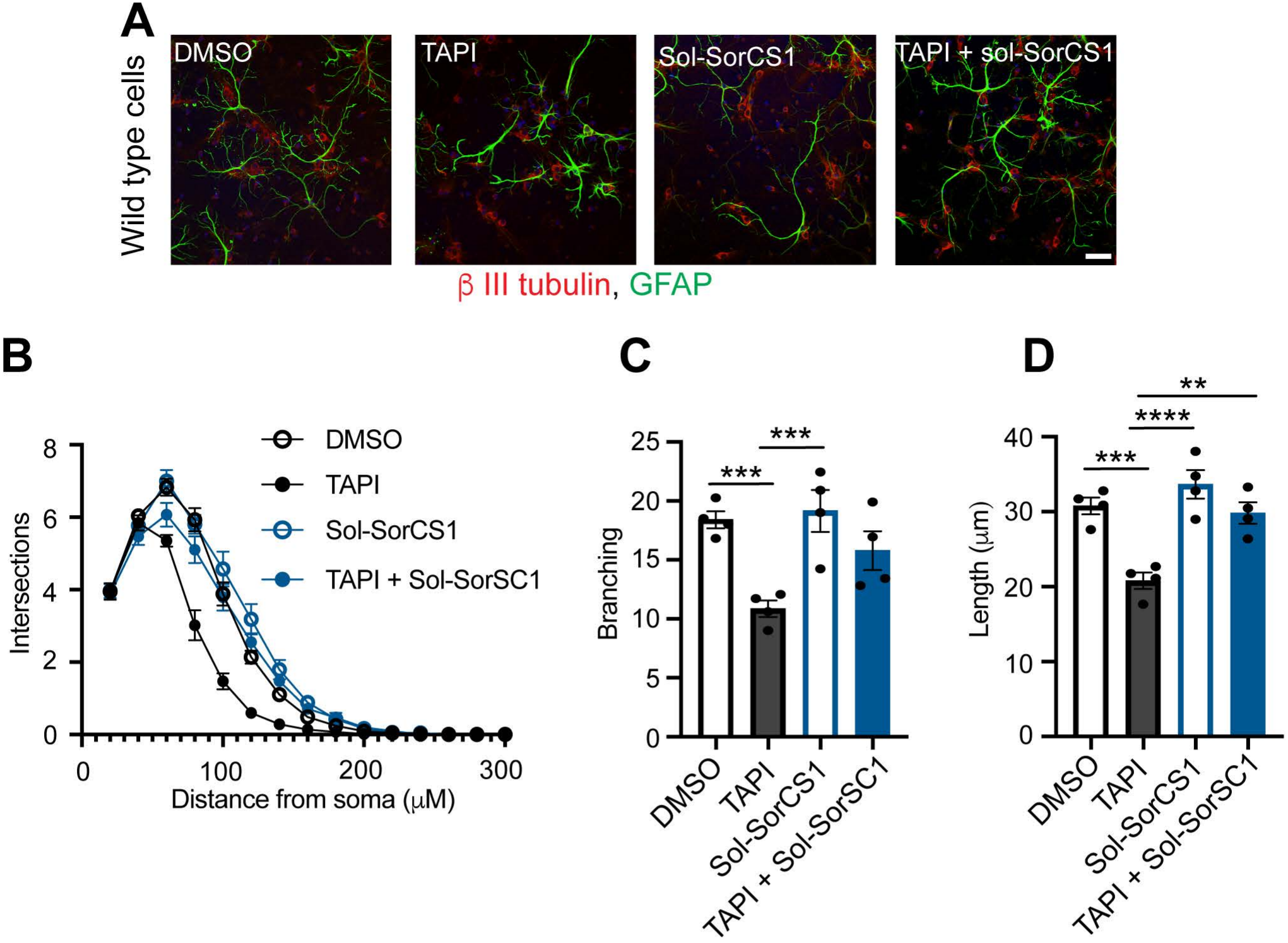
Sol-SorCS1 restores astrocytes morphology caused by blocking the release of endogenous SorCS1. (A) Images of neuron-astrocyte co-cultures treated with either DMSO (control), TAPI, sol-SorCS1 or TAPI and sol-SorCS1. Scale bar, 50 μm. (B-D) Sholl profile (B), branching points (C) and total length (D) of astrocytes treated with either DMSO (control), TAPI, sol-SorCS1 or TAPI and sol-SorCS1. Data are represented as mean ± s.e.m. Statistical test from one-way ANOVA corrected by turkey’s post hoc test: *\*\*p<0.01, ***p<0.001, ****p<0.0001*.

**Fig. S5.**
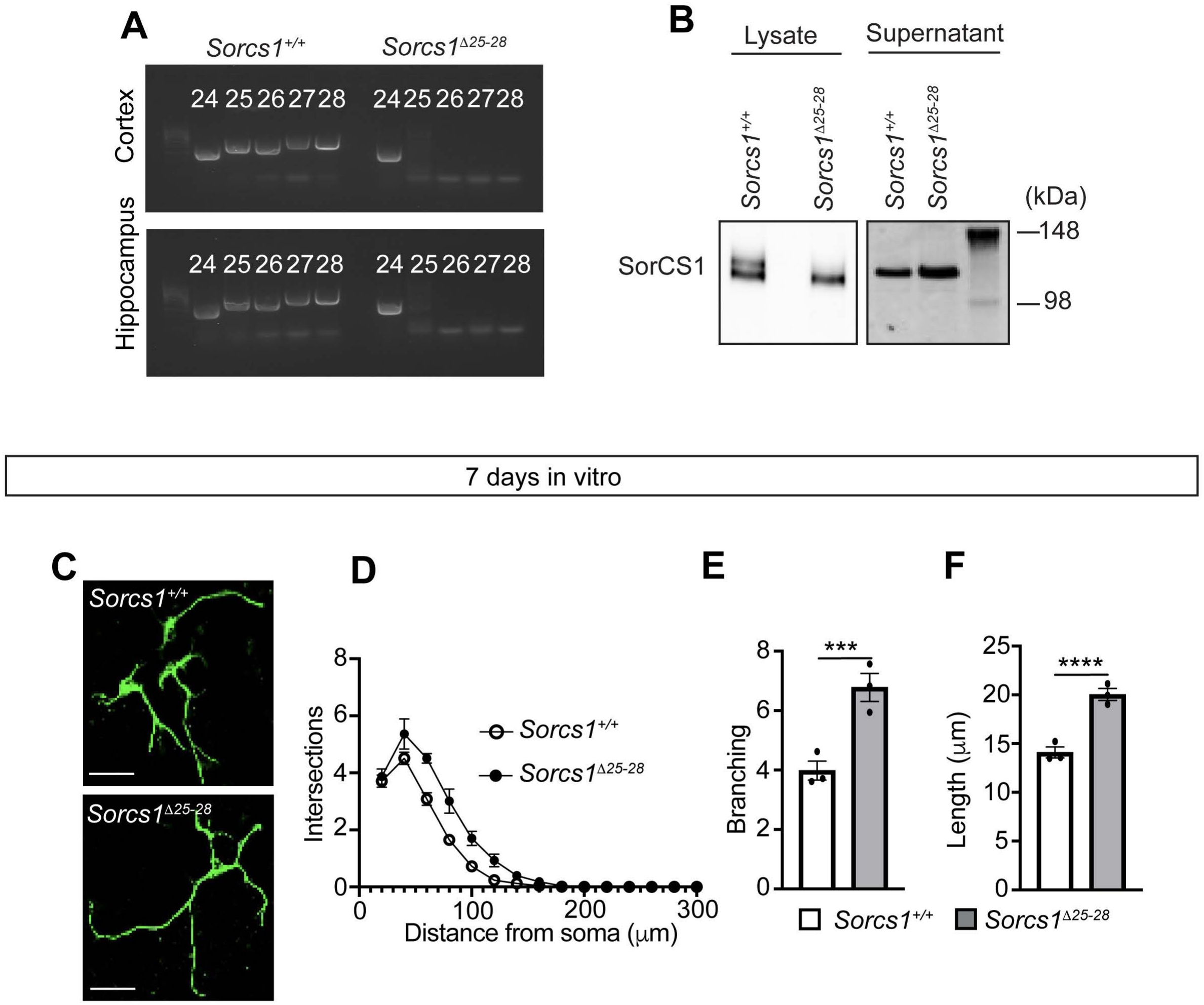
Validation of *SorCS1^Δ**25-28**^* mutant mice. (A) RT-PCR of exons 24-28 of SorCS1. (B) Immunoblot of SorCS1 protein in lysate of *Sorcs1^+/+^* and *Sorcs1^Δ25-28^* cortex and media of *Sorcs1^+/+^* and *Sorcs1^Δ25-28^* cortical neurons cultured for 7 days *in vitro* (DIV7). (E) Images of *Sorcs1^+/+^*and *Sorcs1^Δ25-28^* cortical astrocytes grown for DIV7. Scale bar, 50 μm. (F-H) Sholl profile (F), branching points (G) and total length (H) of DIV7 *Sorcs1^+/+^*and *Sorcs1^Δ25-28^* cortical astrocytes. Data are represented as mean ± s.e.m. Statistical test from unpaired, two-tailed t test: *\*\*p<0.01, ***p<0.001, ****p<0.0001*.

**Fig. S6.**
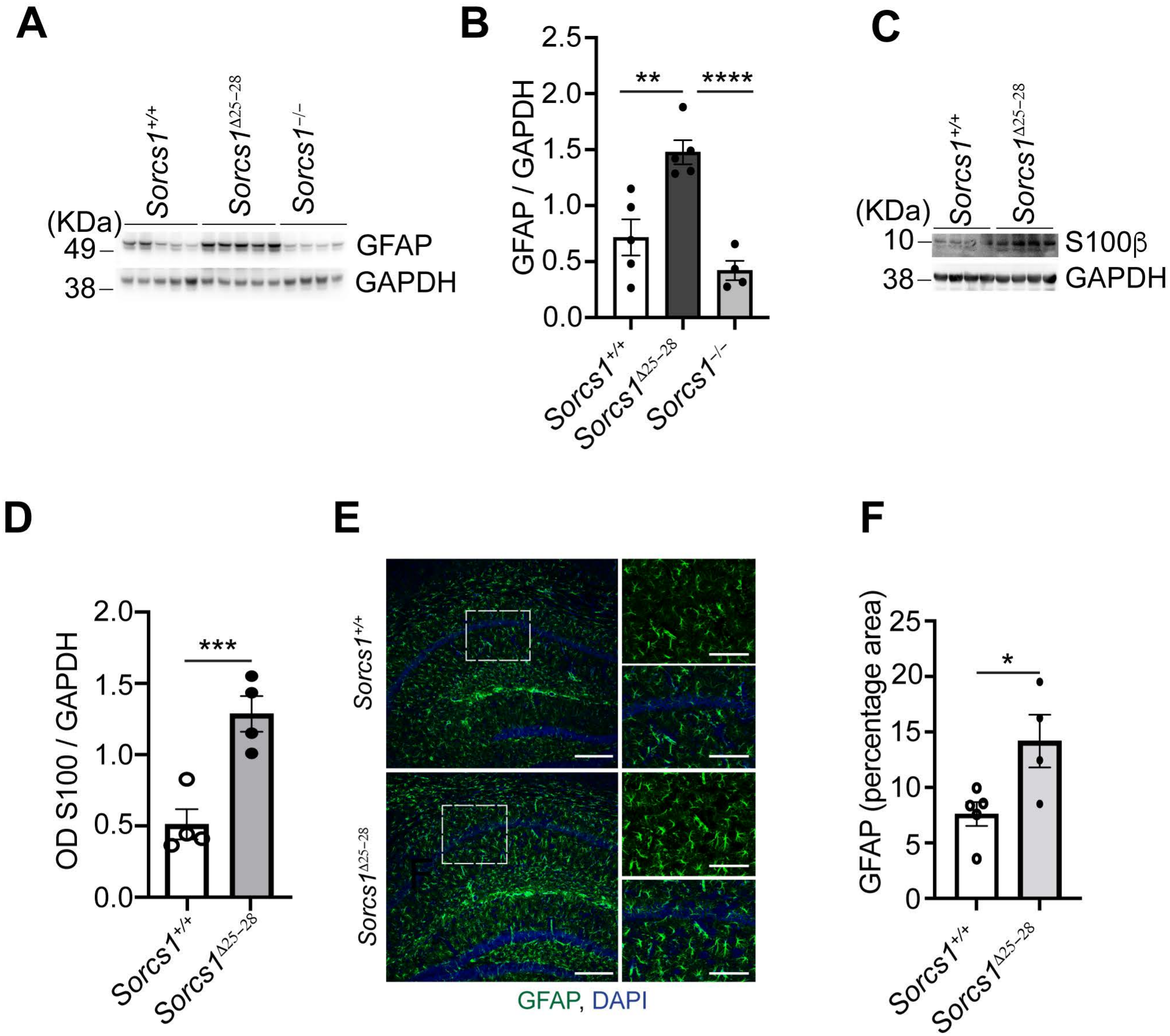
Soluble SorCS1 activates hippocampal astrocytes *in vivo*. (A) Western blots of Sorcs*1^+/+^*, *Sorcs1^Δ25-28^ and Sorcs1^-/-^ hippocampal* lysate probed for GFAP and GAPDH. (B) Quantification of GFAP protein levels in *Sorcs1^+/+^*, *Sorcs1^Δ25-28^ and Sorcs1^-/-^ hippocampi*. (C) Immunoblots of Sorcs*1^+/+^* and *Sorcs1^Δ25-28^* hippocampal lysate probed for S100β and GAPDH. (D) Levels of S100β protein in *Sorcs1^+/+^* and *Sorcs1^Δ25-28^* hippocampi. (E) Representative images of *Sorcs1^+/+^* and *Sorcs1^Δ25-28^* hippocampi stained with anti-GFAP. Scale bars 200 μm and 100 μm for the inset. (F) Quantification of GFAP area in the hippocampi of *Sorcs1^+/+^* and *Sorcs1^Δ25-28^.* Representative of 4 or more independent biological experiments or animals per condition. Data are represented as mean ± s.e.m. Statistical test from one-way ANOVA corrected by turkey’s post hoc test and unpaired, two-tailed t test: *\*p<0.05, **p<0.01, ***p<0.001, ****p<0.0001*.

**Fig. S7.**
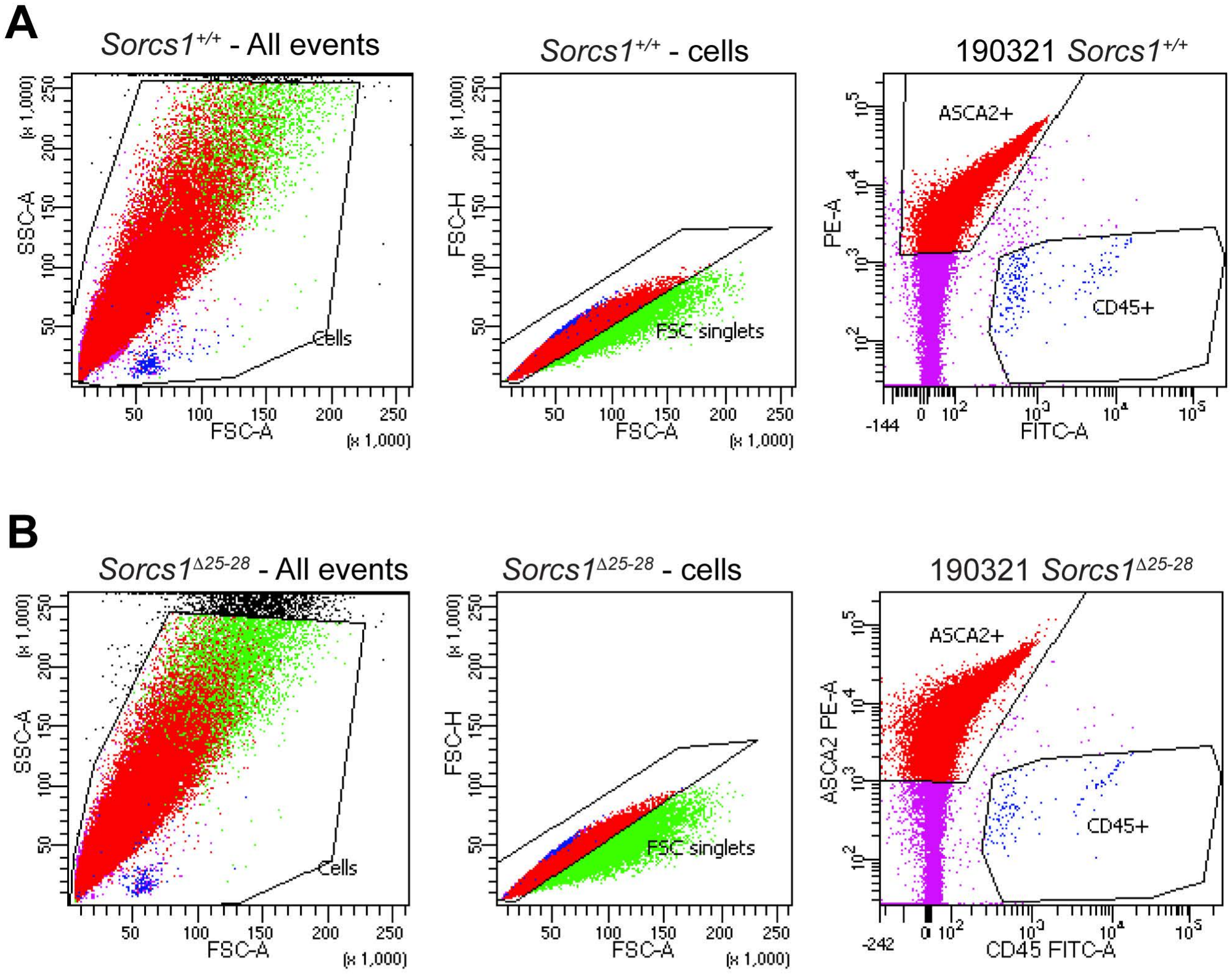
Representative micrograph of flow cytometric gating strategy for isolating astrocytes. (A and B) Scatter plots of *Sorcs1^+/+^* (A) and *Sorcs1^Δ25-28^* (B) cortical astrocytes. Left panels shows forward (FSC) and side scatter (SSC) identifying cells, middle panels show identifies single cells and right panels ASCA2^+^ astrocytes.

**Fig. S8.**
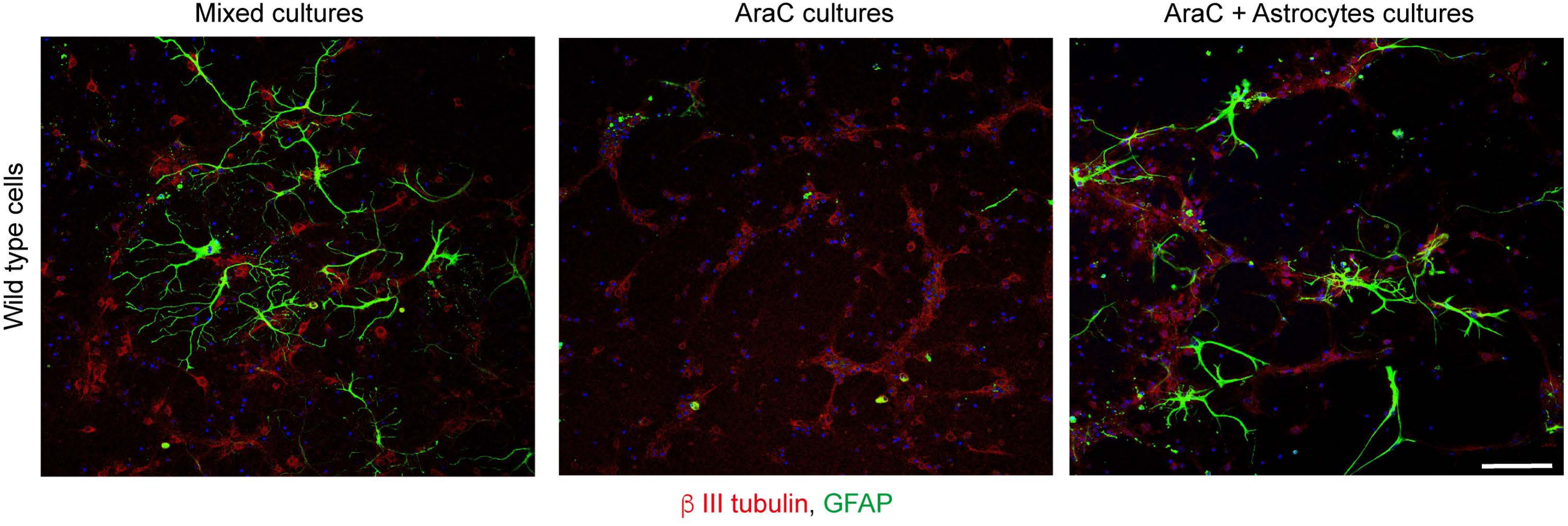
Astrocytes-neuronal cultures strategy. Left panel shows mixed cultures (neurons and astrocytes), middle panes show cultures deprived of astrocytes after AraC treatment and right panels shows cultures after astrocytes are put back after AraC treatment. Scale bar, 50 μm.

**Fig. S9.**
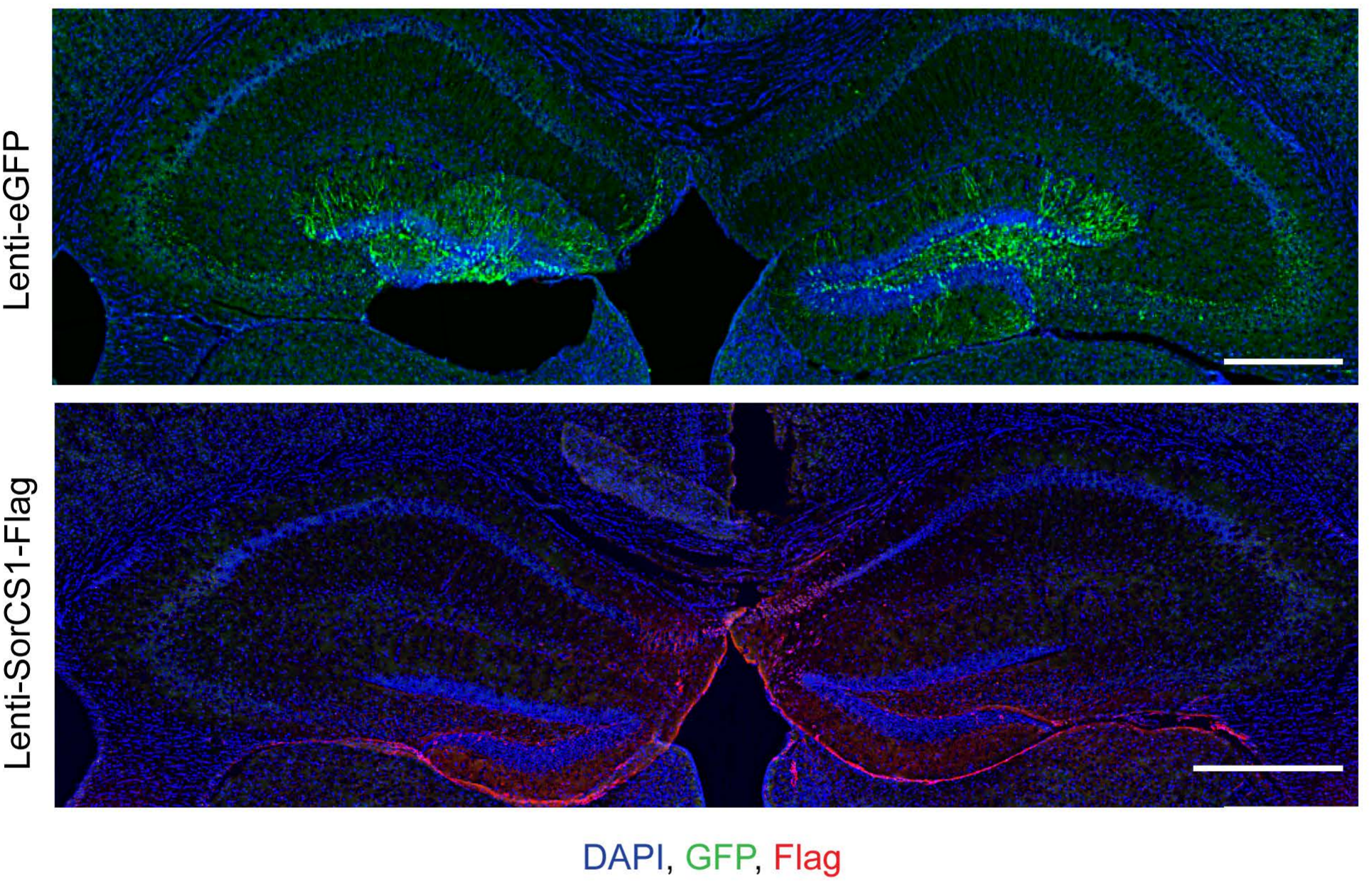
Validation of virus. Expression of eGFP and FLAG in the hippocampus of mice injected with eGFP or sol-SorCS1-FLAG in dentate gyrus. Scale bars, 500μm.

